# DYNAMIN-RELATED PROTEIN 1A Interacts with SEIPIN and LDIP to Modulate Lipid Droplet Biogenesis

**DOI:** 10.64898/2026.12.07.770361

**Authors:** Yingqi Cai, Nicolas Esnay, You Wang, Satinder K. Gidda, Damien Seay, Sebastian Y. Bednarek, John Dyer, Robert T. Mullen, Kent D. Chapman

## Abstract

Lipid droplets (LDs) are endoplasmic reticulum (ER)-derived subcellular compartments that store neutral lipids within the aqueous cytoplasm and play pivotal roles in plant development, stress responses, and energy storage. Despite their importance, the molecular mechanisms underlying LD biogenesis are not fully understood. Previous studies identified proteins key to LD biogenesis in plant cells, including SEIPIN and LD-ASSOCIATED PROTEIN-INTERACTING PROTEN (LDIP). Here, using complementary biochemistry, cell biology, and genetic approaches, we identified DYNAMIN-RELATED PROTEIN 1A (DRP1A) as an additional factor that functionally interacts with SEIPIN1 and LDIP during LD biogenesis. DRP1A is a member of the dynamin guanosine triphosphatase family with established roles in vesicle trafficking in *Arabidopsis thaliana*.

Disruption of *DRP1A* results in aberrant LD morphology in Arabidopsis seeds, a phenotype resembling but distinct from the LD defects observed in *ldip* and *seipin* loss-of-function mutants. Further analyses of ER and LD morphology and protein subcellular localization studies suggest that DRP1A may contribute to the spatial organization of SEIPIN-mediated LD-forming sites at the ER and promote the redistribution of LDIP from the ER to LDs, thereby facilitating proper formation of cytoplasmic LDs. These findings reveal a previously unrecognized connection between DRP1A and the LD biogenesis machinery and provide new insights into the cellular mechanism modulating LD biogenesis in plant cells.

**One-sentence summary:** The dynamin-related protein DRP1A cooperates with key components of the lipid droplet biogenesis machinery, SEIPIN and LDIP, to facilitate lipid droplet formation in plant cells.

The author responsible for distribution of materials integral to the findings presented in this article in accordance with the policy described in the Instructions for Authors is: Yingqi Cai.

## Introduction

Lipid droplets (LDs) are cell organelles that compartmentalize hydrophobic lipid molecules within the aqueous cytoplasm. They consist of a core of neutral lipids, mostly triacylglycerols (TAGs), surrounded by a phospholipid monolayer decorated with proteins that regulate LD dynamics, mobilization, and interactions with other cellular compartments (Cai and Horn 2025; Guzha et al. 2023; Pyc et al. 2017a). In plants, LDs are particularly abundant in seeds, where they serve as major reservoirs of carbon and energy to support seed germination and seedling establishment. However, LDs are not restricted to seeds and exist, although generally at low abundance, in diverse vegetative and reproductive tissues (Pyc et al. 2017a). Increasing evidence indicates that LDs in non-seed tissues have functions beyond energy storage, including lipid homeostasis, membrane remodeling, and adaptation to environmental stress (Bouchnak et al. 2023). For example, LD dynamics modulated by LD-ASSOCIATED PROTEINS (LDAPs) have been shown to play important roles in plant development and responses to abiotic stresses, which often result dramatic increases in LD abundance (Gidda et al. 2016; Kim et al. 2016). In addition, LDs have been implicated in plant drought tolerance through their effects on stomata development and dynamics (Aubert et al. 2010; Ge et al. 2022). In response to biotic stresses, LDs often increase in abundance in vegetative tissues upon pathogen infection, and a recent study has revealed that they contribute to salicylic acid-dependent antiviral defense in plants (Bouchnak et al. 2023; Zhou et al. 2026).

LDs are derived from the endoplasmic reticulum (ER) through a process involving TAG accumulation within the ER bilayer, formation and growth of nascent LDs, and release of LDs from the ER to form cytoplasmic LDs (Pyc et al. 2017a). Although the subcellular location and general process of LD biogenesis are conserved among eukaryotes, recent studies in plants have identified proteins with specialized functions in modulating LD biogenesis in plant cells (Cai and Horn 2025). SEIPIN is a core component of the cellular machinery for LD biogenesis. Studies in yeast, Drosophila, and humans have revealed that SEIPIN proteins form ring-like oligomeric structures at ER-LD junctions, where they function together with other protein factors to coordinate LD formation (Arlt et al. 2022; Sui et al. 2018; Yan, R. et al. 2018). SEIPINs in plants share the conserved function of promoting LD proliferation. However, unlike the single SEIPIN isoform found in yeast and animals, vascular plants possess multiple SEIPIN isoforms that regulate LD number and size to meet tissue-specific demands for lipid accumulation. In *Arabidopsis thaliana*, three SEIPIN isoforms have been identified. SEIPIN1 preferentially produces large LDs in seeds, where lipid accumulation is substantial, whereas SEIPIN2 and SEIPIN3 promote the formation of smaller LDs that are more compatible with the dynamic nature of LDs in vegetative tissues (Cai et al. 2015). Disruption of all three SEIPINs in Arabidopsis results in aberrant, supersized LDs in seeds, reflecting impaired LD biogenesis under conditions of massive neutral lipid production (Cai et al. 2015; Taurino et al. 2018). Further studies of SEIPIN-interacting proteins have identified additional factors involved in LD biogenesis. LDAP-INTERACTING PROTEIN (LDIP) interacts with the SEIPIN complex at the ER, presumably forming a hydrophobic pocket with SEIPIN to accommodate TAG accumulation and initiate LD formation (Pyc et al. 2017b; Pyc et al. 2021). As the nascent LD grows, LDIP dissociates from SEIPIN and moves to the LD surface, where it interacts with LDAP to modulate LD growth (Pyc et al. 2021). SEIPIN, on the other hand, remains at the ER and interacts with VESICLE-ASSOCIATED MEMBRANE PROTEIN (VAMP)-ASSOCIATED PROTEIN 27 (VAP27-1), likely contributing to the stabilization of ER-LD junctions (Greer et al. 2020). Disruption of either LDIP or VAP27 in Arabidopsis results in enlarged LDs in seeds, resembling the LD phenotype observed in *seipin1/2/3* triple mutants (Greer et al. 2020; Pyc et al. 2017b).

To further advance our understanding of the molecular mechanism underlying LD biogenesis in plant cells, we searched for additional factors that interact with SEIPIN and LDIP, given their important roles in facilitating LD biogenesis. We performed affinity-capture assays using green fluorescent protein (GFP)-tagged Arabidopsis SEIPIN1 or LDIP as ‘bait’ proteins in *Nicotiana benthamiana* leaf cells. In this study, we identify DYNAMIN-RELATED PROTEIN 1A (DRP1A) as an interactor of both SEIPIN and LDIP and investigate its role in plant LD biogenesis. DRP1A is a member of the plant-specific DRP1 subfamily of dynamin-related guanosine triphosphatases (GTPases) and functions in diverse cellular processes, including endocytosis, intracellular trafficking, cytokinesis, cellulose deposition, cell plate formation, and membrane biogenesis and remodeling (Bednarek and Backues 2010; Fujimoto et al. 2010; Fujimoto and Tsutsumi 2014; Hong et al. 2003a). Consistent with its broad cellular functions, disruption of DRP1A in Arabidopsis results in pleiotropic phenotypes, with defects in embryogenesis, seedling growth, vascular development, and plant reproduction (Collings et al. 2008; Kang et al. 2001; Kang et al. 2003; Sawa et al. 2005). Beyond its roles in plant growth and development, DRP1A also contributes to plant immune responses by facilitating ligand-induced endocytosis of immune receptors (Ekanayake et al. 2021). Our findings reveal a previously unreported role for DRP1A in modulating LD biogenesis, possibly through the spatial organization of SEIPIN-mediated ER-LD junctions along microtubules and facilitating the redistribution of LDIP from the ER to LDs during LD growth. As such, these results connect the established LD biogenesis machinery with cellular factors involved in broader cellular processes.

## Results

### DRPs are candidate interactors of SEIPIN and LDIP

To identify proteins that may participate in LD biogenesis, we previously performed affinity-capture assays in *Nicotiana benthamiana* leaves using ectopically-expressed GFP-tagged Arabidopsis SEIPIN1 and LDIP as ‘bait’ proteins. These experiments identified several proteins potentially associated with SEIPIN1 and LDIP, and the complete list of proteins recovered in these experiments was reported previously by our group (Pyc et al. 2021), and is reproduced here as Supplementary Data Set S1 for ease of access. Here, we focused on DRPs, which were identified in both SEIPIN1 and LDIP affinity-capture experiments. More specifically, peptides corresponding to four *N. benthamiana* DRP1 family proteins and one DRP2 family protein were detected among the proteins co-precipitated with GFP-SEIPIN1 and GFP-LDIP but were absent from the GFP control (Figure 1A; Supplementary Figure S1). In the SEIPIN1 affinity-capture assay, all *N. benthamina* DRPs were detected at relatively high abundance, compared with the bait protein and other proteins identified in the dataset. In contrast, DRP1 family proteins were detected at relatively low abundance in the LDIP pull-down, and DRP2 was not detected in the LDIP pull-downs (Figure 1A).

**Figure 1.**
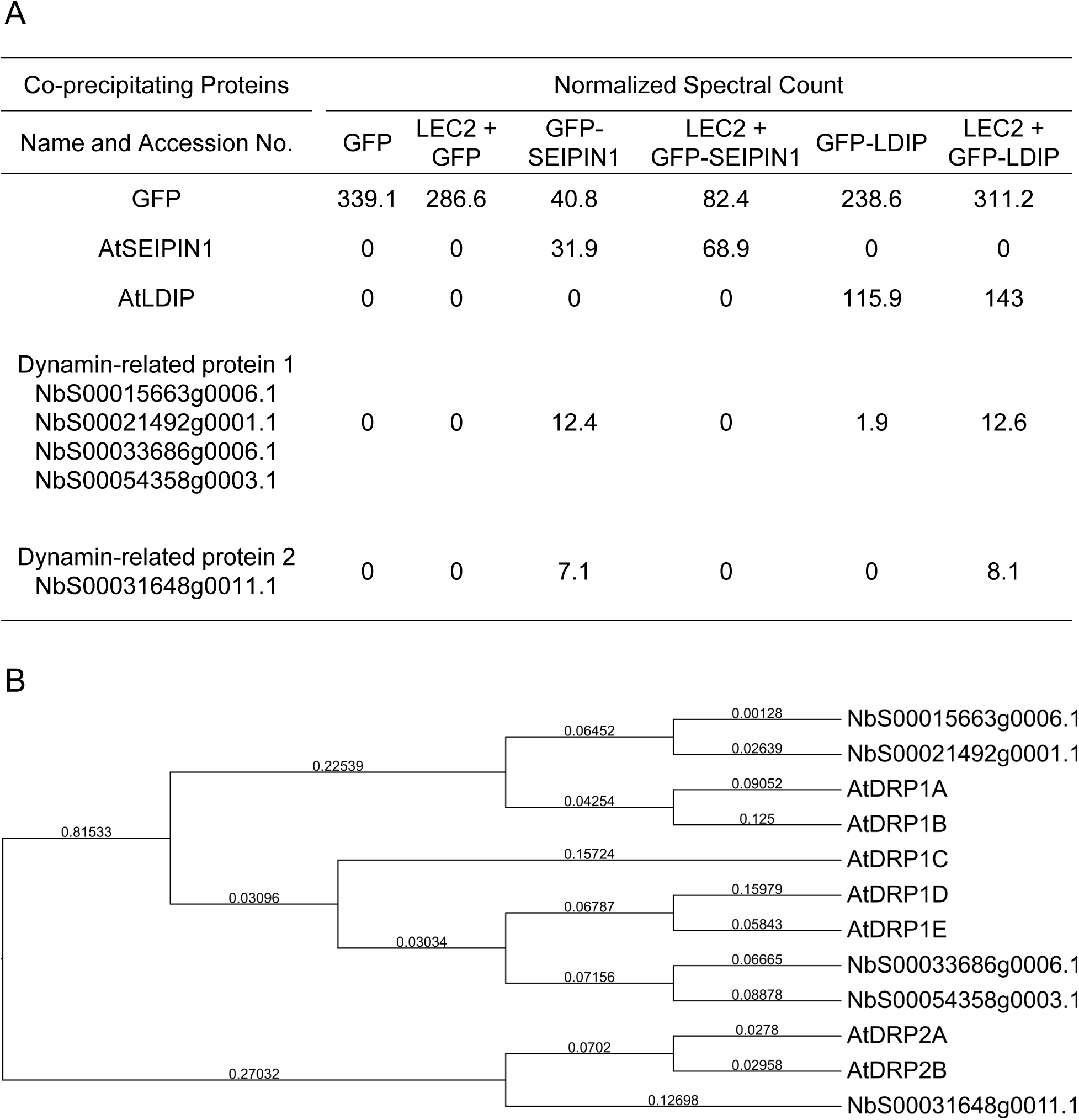
Identification of dynamin-related proteins (DRPs) as candidate interactors of Arabidopsis SEIPIN1 and LDIP. (A) Listed are DRPs that co-immunoprecipitated with transiently expressed GFP-SEIPIN1 or GFP-LDIP, with or without co-expression of Arabidopsis LEC2 in *N. benthamiana* leaves. Protein quantities are represented by peptide spectra counts normalized to the average of the sums of all samples. Spectra counts for DRP1 family proteins were analyzed as a group due to shared peptide fragments. The detected DRP peptide fragments, along with the corresponding full-length DRP protein sequences, are presented in Figure S1. The accession numbers and annotations of *N. benthamiana* proteins were obtained from the *N. benthamiana* draft genome v0.4.4, downloaded from the Sol Genomics Network (www.solgenomics.net). A complete list of the co-precipitated proteins is provided in Supplementary Data Set S1 reproduced from Pyc et al. (2021). Raw proteomic data are available through the ProteomeXchange Consortium via the PRIDE partner repository under accession number PXD023043. (B) Phylogenic analysis of Arabidopsis and *N. benthamiana* DRPs. Branch lengths, which indicate the amount of evolutionary change, are represented by the numbers on the corresponding branches. The protein sequence alignment used to generate the phylogenetic tree is shown in Figure S2.

Because *N. benthamiana* leaves normally accumulate relatively low levels of TAG, LEAFY COTYLEDON2 (LEC2), a transcription factor that activates genes associated with lipid biosynthesis and LD proliferation during seed development, was co-expressed with SEIPIN1 or LDIP to stimulate TAG accumulation in *N. benthamiana* leaves and determine whether these interactions are influenced by LEC2-induced storage lipid accumulation (Feeney et al. 2013; Kim et al. 2013; Santos Mendoza et al. 2005). Notably, in the presence of LEC2, DRPs were no longer detected in the SEIPIN1 affinity-capture samples but were enriched in the LDIP pull-downs (Figure 1A). Thus, DRPs seem to interact with SEIPIN and LDIP in a LEC2-responsive manner, with DRPs preferentially associated with SEIPIN in the absence of LEC2, but with LDIP in the presence of LEC2.

To identify the corresponding DRP homologs in *Arabidopsis thaliana* (AtDRPs), we performed BLASTP searches using the deduced polypeptide sequences of *N. benthamiana* DRPs (NbDRPs) against the Arabidopsis protein database. Then, phylogenetic analysis identified AtDRP1A and AtDRP1E as the closest Arabidopsis homologs of the NbDRP1 family proteins and AtDRP2A and AtDRP2B as the closest Arabidopsis homologs of NbDRP2 (Figure 1B; Supplementary Figure S2). Therefore, AtDRP1A, AtDRP1E, AtDRP2A, and AtDRP2B were selected as candidate DRPs for further investigation of their potential roles in LD biogenesis.

### DRP1A is required for proper formation of LDs in Arabidopsis seeds

To determine whether Arabidopsis DRP1A, DRP1E, DRP2A, and DRP2B play a role in LD formation, we examined LD morphology in mature seeds of corresponding loss-of-function mutants. Among the mutant lines tested, only *drp1a* mutants exhibited aberrant LD morphology, whereas no apparent LD phenotypes were observed in *drp1e*, *drp2a*, or *drp2b* mutants (Figure 2A; Supplementary Figure S3). Disruption of *DRP1A* resulted in aberrant, enlarged LDs, resembling the LD phenotypes previously observed in *seipin1/2/3* and *ldip* mutants (Figure 2A) (Pyc et al. 2017b; Pyc et al. 2021; Taurino et al. 2018). This phenotype was consistently observed in three independent *drp1a* mutant lines derived from two Arabidopsis ecotypes, indicating that it was not specific to a particular mutant allele or genetic background. The *drp1a_salk* and *drp1a-2* lines are T-DNA insertion knockout mutants (Supplementary Figure S4) in the Columbia-0 (Col-0) and Wassilewskija (Ws) backgrounds, respectively, whereas *drp1a_rsw9* carries a single-nucleotide mutation in *DRP1A* that results in a null allele with undetectable DRP1A protein in the Col-0 background (Collings et al. 2008; Ekanayake et al. 2021; Kang et al. 2003). Together, these results indicate that DRP1A is required for proper LD formation in Arabidopsis seeds. Thus, we next focused on exploring the role of DRP1A in LD formation.

**Figure 2.**
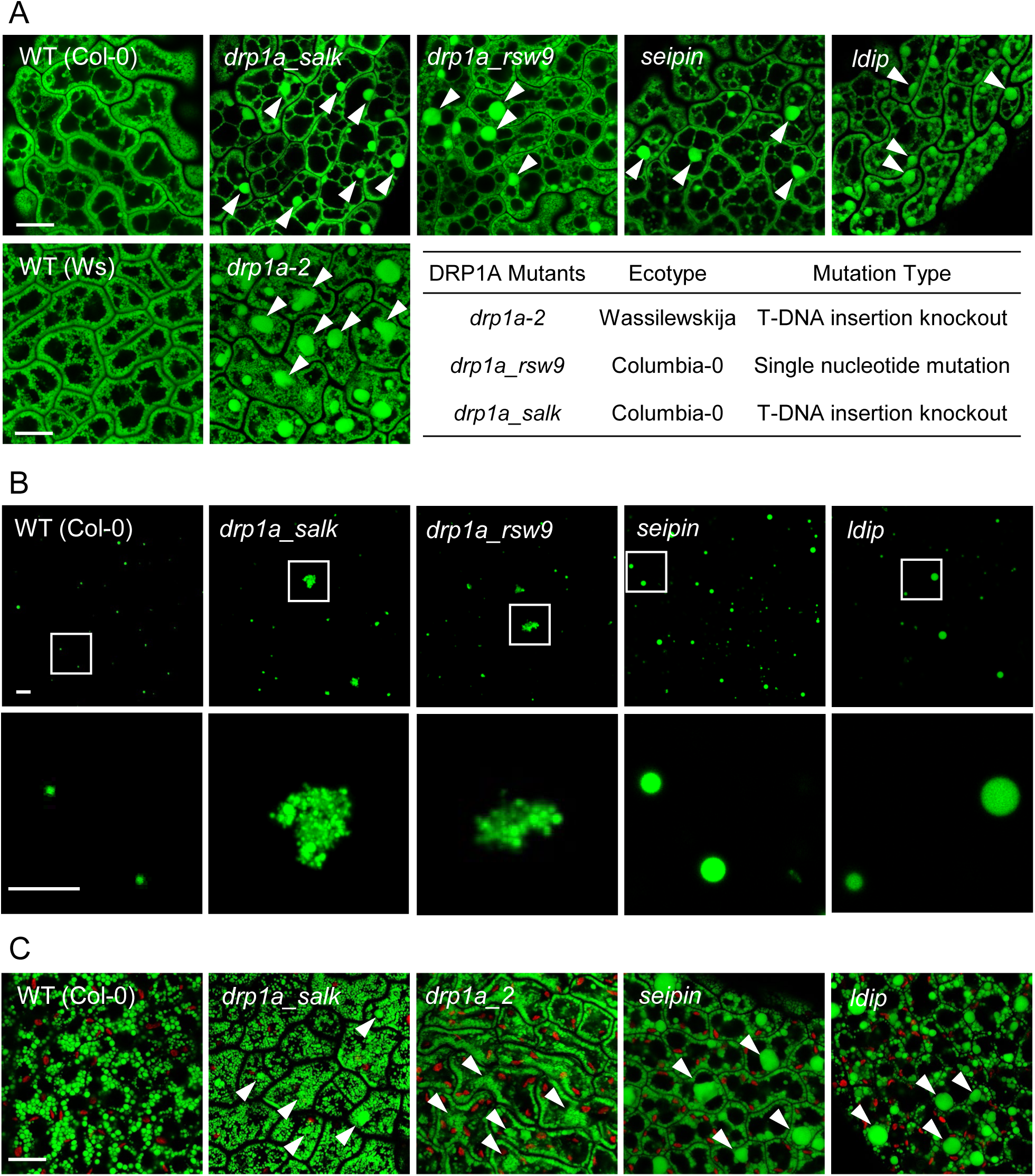
Lipid droplet (LD) phenotypes in mature and developing seeds of Arabidopsis *drp1a* loss-of-function mutants. Two Arabidopsis *drp1a* mutant lines, *drp1a_salk* and *drp1a_rsw9*, from the Columbia-0 (Col-0) ecotype, and one *drp1a* mutant line, *drp1a_2*, from the Wassilewslija (Ws) ecotype were analyzed for LD morphology in seeds. LDs were stained with BODIPY and shown in green. Scale bars = 10 µm. (A) Representative confocal microscopy images of LDs in mature dry seeds of *drp1a*, *seipin*, *ldip*, and their corresponding wild-type (WT) lines. Super-sized LDs are indicated by arrowheads. (B) LDs isolated from seeds of drp1a, seipin, and ldip mutants. Boxes represent the LDs shown at higher magnification in the panels below. (C) Representative confocal microscopy images of LDs in developing seeds at 12 days post-pollination. Red color indicates chloroplast autofluorescence. Aberrant, enlarged LDs and LD clusters are indicated by arrowheads.

To examine LD morphology in greater detail, we isolated LDs from mature seeds of *drp1a*, *ldip*, and *seipin1/2/3* mutants and their corresponding wild-type plants. Confocal microscopy of isolated LDs revealed that, compared with the well-dispersed, relatively small LDs from wild-type seeds, LDs from *ldip* and *seipin* mutants were markedly enlarged, whereas LDs from *drp1a* mutants formed aggregates and that, individually, were more comparable in size to the enlarged LDs from *ldip* and *seipin* mutants (Figure 2B). Together, the in situ and isolated LD imaging results suggest that disruption of *DRP1A* promotes the formation of LD aggregates. These aggregates appear as single enlarged LDs when visualized in situ by confocal fluorescence microscopy, likely because of the limited intracellular space in mature seed cells.

We further explored LD morphology during seed development at 12 days after pollination (DAP), a stage known for rapid storage lipid synthesis (Baud et al. 2008), to examine the role of DRP1A during active LD biogenesis. As shown in Figure 2C, developing *drp1a* seeds contained aggregates of numerous small LDs, whereas *seipin* and *ldip* mutants displayed enlarged LDs similar to those observed in mature, desiccated seeds. These observations indicate that DRP1A is required for proper LD formation. However, the distinct LD phenotype of *drp1a* suggests that DRP1A may function through a mechanism that differs from or complements the functions of SEIPIN and LDIP during LD biogenesis.

### DRP1A primarily localizes to microtubules and partially associates with SEIPIN1 and LDIP in plant cells

We next investigated the subcellular localization of DRP1A in plant cells. GFP-tagged DRP1A was transiently expressed in *N. benthamiana* leaves, and the subcellular localization of GFP-DRP1A was assessed by confocal laser-scanning microscopy. As shown in Figure 3, the distribution pattern of GFP-DRP1A resembled that of microtubules. Thus, to further determine whether DRP1A localizes to microtubules, GFP-DRP1A was co-expressed with a microtubule marker consisting of mCherry fused to the microtubule binding domain of the mouse MICROTUBULE-ASSOCUATED PROTEIN 4 (MAP4) (Marc et al. 1998). Confocal microscopy revealed substantial overlap between GFP-DRP1A and mCherry-MAP4 fluorescence signals (Figure 3; Supplementary Figure S5), suggesting that DRP1A primarily localizes to microtubules, consistent with previous observations in suspension-cultured cells (Hong et al. 2003b; Sawa et al. 2005).

**Figure 3.**
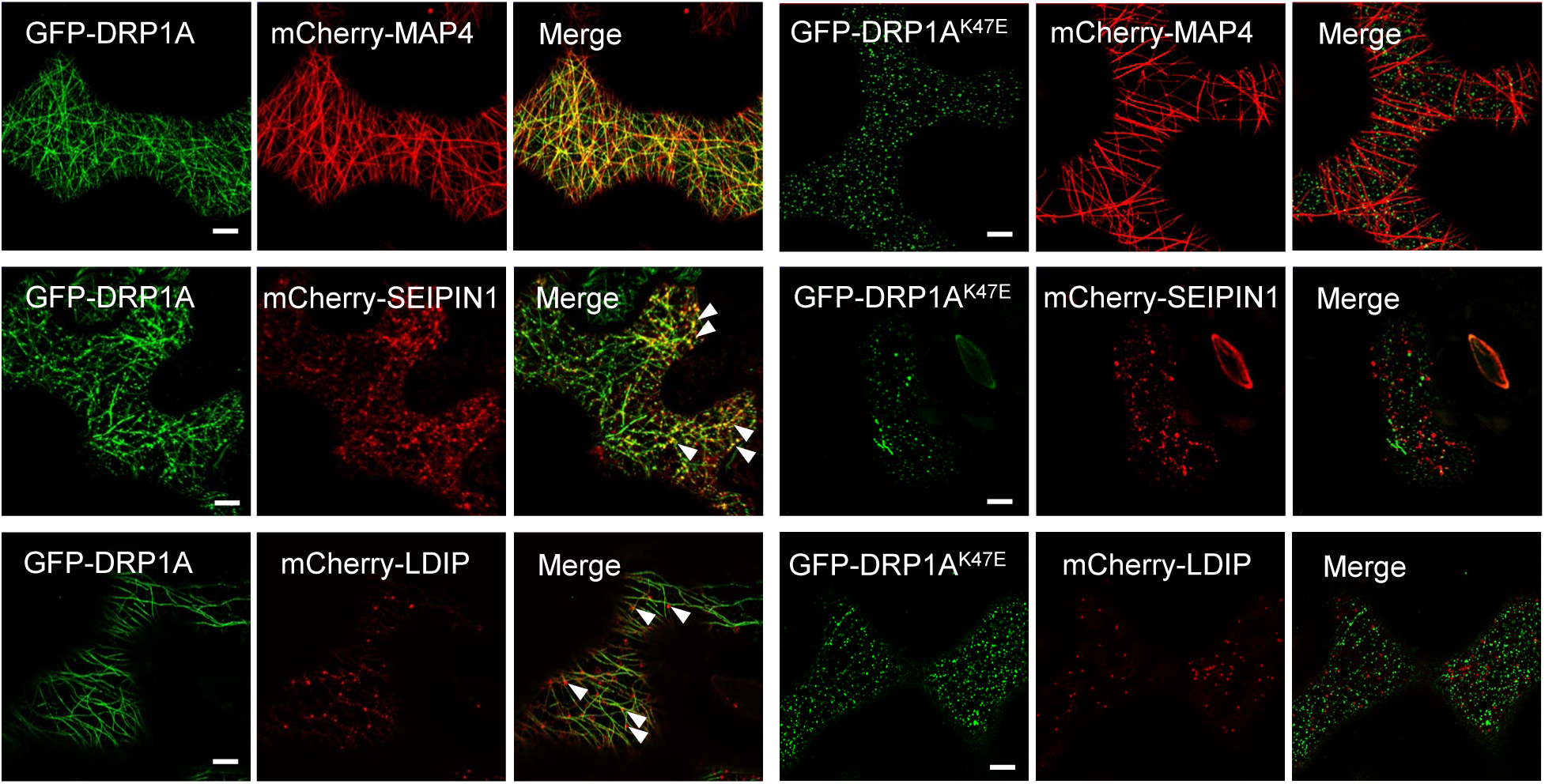
Subcellular localization of DRP1A in plant cells. Representative confocal microscopy images of *N. benthamiana* leaf cells transiently co-expressing GFP-tagged DRP1A or DRP1A^K47E^ with mCherry-tagged MAP4, SEIPIN1, or LDIP, as indicated by panel labels. Leaf samples were collected 3 d post infiltration. Arrowheads indicate representative sites of DRP1A co-localization with SEIPIN1 or LDIP. Images are projections of z-stack series, Scale bars = 5 µm. Colocalization of fluorescent proteins in this figure was quantified using Manders’ overlap coefficients (Supplementary Figure S5).

Because DRP1A was identified as a potential interactor of both SEIPIN1 and LDIP (Figure 1), we next examined its subcellular distribution relative to these proteins. GFP-tagged DRP1A was co-expressed with mCherry-tagged SEIPIN1 or LDIP in *N. benthamiana* leaves. As shown in Figure 3 and Supplementary Figure S5, substantial overlap was observed between GFP-DRP1A and mCherry-SEIPIN1, and mCherry-LDIP puncta were frequently found in close proximity to GFP-DRP1A. These data suggest that DRP1A at least partially associates with SEIPIN1 and LDIP. Previous studies demonstrated that mutation in the conserved GTP-binding site of DRP1A (i.e., lysine residue at position 47) significantly reduced its GTPase activity, which is critical for dynamin function (Yan et al. 2011). In contrast to wild-type DRP1A, the DRP1A^K47E^ mutant protein formed small puncta and no longer overlapped with microtubules, SEIPIN1, or LDIP (Figure 3; Supplementary Figure S5), suggesting that the K47E mutation significantly alters the subcellular localization of DRP1A and disrupts its association with microtubules, SEIPIN1, and LDIP. We therefore took advantage of this mutated DRP1A as a negative, non-functional comparison in subsequent experiments.

### DRP1A interacts with SEIPIN1 in the absence of LEC2 and with LDIP in the presence of LEC2

To determine whether DRP1A interacts with SEIPIN and LDIP in planta, we performed bimolecular fluorescence complementation (BiFC) assays in *N. benthamiana* leaves using wild-type DRP1A or DRP1A^K47E^ mutant fused to the C-terminal half of the cyan fluorescent protein (CFP), and SEIPIN1 or LDIP fused to the N-terminal half of the Venus fluorescent protein. BiFC signals were detected only between wild-type DRP1A and SEIPIN1 (Figure 4, A and B). To further explore where the interaction occurred within cells, the DRP1A-SEIPIN1 BiFC pair was co-expressed with a microtubule (mCherry-MAP4) or ER (CFP-HDEL) reporter. Alternatively, leaves co-expressing the DRP1A-SEIPIN1 BiFC pair were stained with BODIPY to visualize LDs. Confocal microscopy revealed that the puncta corresponding to DRP1A-SEIPIN1 interaction overlapped with both the ER and microtubule markers and were frequently localized near LDs (Figure 4C; Supplementary Figure S6). These observations suggest that DRP1A and SEIPIN1 interact at ER-microtubule contact sites closely associated with LDs.

**Figure 4.**
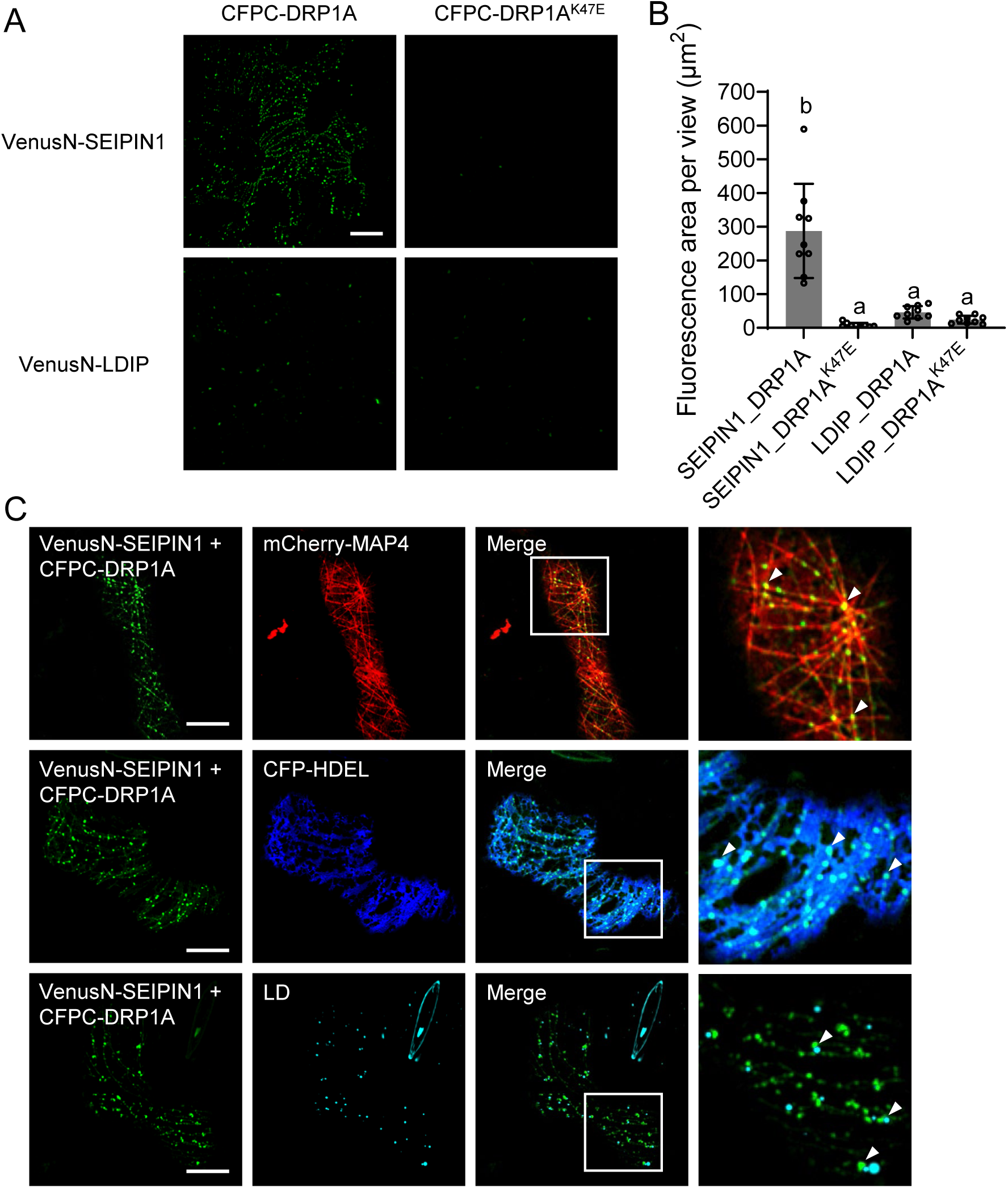
Interaction of DRP1A and SEIPIN1 detected by the bimolecular fluorescence complementation (BiFC) assay in *N. benthamiana* leaf cells in the absence of LEC2. (A) Representative confocal microscopy images of *N. benthamiana* leaf cells expressing BiFC pairs of DRP1A or DRP1A^K47E^ with SEIPIN1 or LDIP, as indicated. Leaf samples were imaged 3 d post infiltration. Images are maximum projections of z-stack series. Scale bar = 20 µm. (B) Quantification of the fluorescence signal of corresponding BiFC assays shown in (A). Fluorescence was quantified from nine z-stack series from three independent infiltrations for each BiFC pair. Data are presented as mean fluorescence area per view ± standard deviation (SD) (n = 9). Different letters indicate significant differences among BiFC pairs at *P* < 0.01 as determined by one-way ANOVA and Tukey’s multiple comparisons test. (C) Subcellular localization of DRP1A-SEIPIN1 interaction puncta. Representative confocal microscopy images of *N. benthamiana* leaf cells expressing the DRP1A/SEIPIN1 BiFC pair. The ER, microtubules and LDs were visualized by fluorescence from CFP-HDEL, mCherry-MAP4, and MDH staining, respectively. Arrowheads indicate representative DRP1A-SEIPIN1 interaction puncta that overlap with the ER and microtubules or are associated with LDs. The boxes represent the portion of the cells shown at higher magnification in the panels to the right. Scale bars = 10 µm. Colocalization of BiFC signals with fluorescent markers was quantified using Manders’ overlap coefficients (Supplementary Figure S6).

As shown by affinity capture assays, DRP1A interaction with SEIPIN1 and LDIP is modulated by LEC2 expression (Figure 1A). To investigate this further, we next examined these interactions with BiFC assays in the presence of LEC2. Co-expression of LEC2 abolished BiFC signal between DRP1A and SEIPIN1, whereas numerous BiFC puncta were detected in cells co-expressing the DRP1A-LDIP BiFC pair and LEC2 (Figure 5, A and B), consistent with the results of the affinity-capture assay (Figure 1A). The loss of the DRP1A-SEIPIN1 BiFC signal in the presence of LEC2 (Figure 5, A and B) and the lack of the DRP1A-LDIP BiFC signal in the absence of LEC2 (Figure 4, A and B) further argues against the possibility that the observed signal resulted from nonspecific fluorescence caused by close proximity of the tested proteins. Similar to the DRP1A-SEIPIN1 interaction, DRP1A-LDIP BiFC puncta overlapped with both ER and microtubule markers and were frequently associated with LDs (Figure 5C; Supplementary Figure S6). Notably, DRP1A-SEIPIN1 BiFC fluorescence signal appeared to localize along ER tubules (Figure 4, A and C), whereas this distribution pattern was not observed in the DRP1A-LDIP BiFC assay (Figure 5, A and C), suggesting that these interactions may contribute to distinct subcellular functions of DRP1A. Nevertheless, these results demonstrate that DRP1A interacts with both SEIPIN1 and LDIP in planta and that these interactions are differentially affected by LEC2.

**Figure 5.**
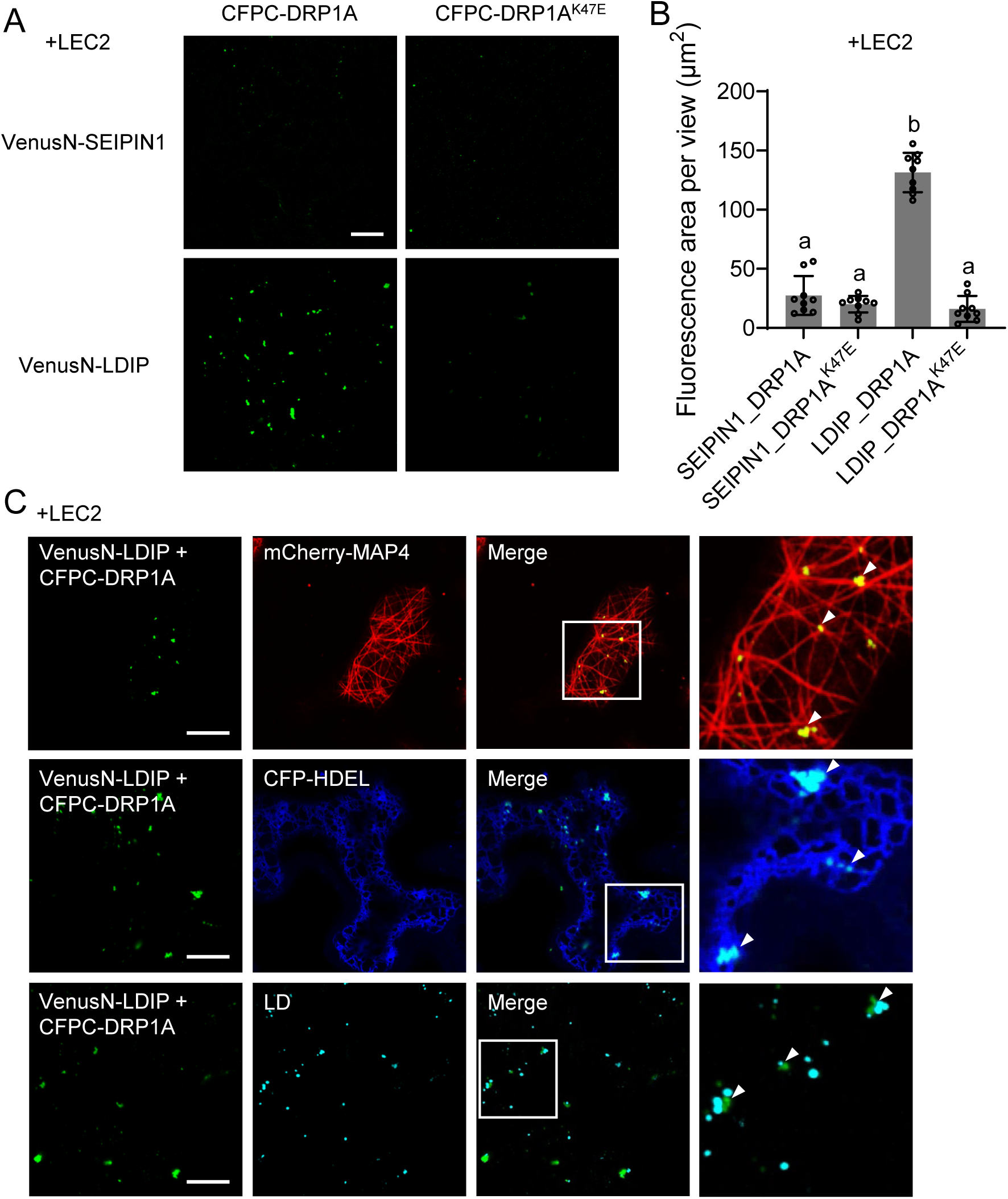
Interaction of DRP1A and LDIP detected by the bimolecular fluorescence complementation (BiFC) assay in *N. benthamiana* leaf cells in the presence of LEC2. (A) Representative confocal microscopy images of *N. benthamiana* leaf cells co-expressing LEC2 and BiFC pairs of DRP1A or DRP1A^K47E^ and SEIPIN1 or LDIP. Leaf samples were imaged 3 d post infiltration. Images are maximum projections of z-stack series. Scale bar = 20 µm. (B) Quantification of the fluorescence signal of corresponding BiFC assays shown in (A). Fluorescence was quantified from nine z-stack series from three independent infiltrations for each BiFC pair. Data are presented as mean fluorescence area per view ±SD (n = 9). Different letters indicate significant differences among BiFC pairs at *P* < 0.01 as determined by one-way ANOVA and Tukey’s multiple comparisons test. (C) Subcellular localization of DRP1A-LDIP interaction puncta in the presence of LEC2. Representative confocal microscopy images of *N. benthamiana* leaf cells expressing the DRP1A/LDIP BiFC pair together with LEC2. The ER, microtubules and LDs were visualized by fluorescence from CFP-HDEL, mCherry-MAP4, and MDH staining, respectively. Arrowheads indicate representative DRP1A-LDIP interaction puncta that overlap with the ER and microtubules or are associated with LDs. The boxes represent the portion of the cells shown at higher magnification in the panels to the right. Scale bars = 10 µm. Colocalization of BiFC signals with fluorescent markers was quantified using Manders’ overlap coefficients (Supplementary Figure S6).

To further examine whether DRP1A interacts with SEIPIN1 and LDIP directly, we performed split-ubiquitin yeast two-hybrid (Y2H) assays using a yeast strain lacking the endogenous *SEIPIN* gene. Deletion of the endogenous *SEIPIN* gene minimized potential background interactions mediated by yeast SEIPIN. Protein–protein interactions were assessed based on yeast cell growth on selective media plates containing different concentrations of methionine, which were used to repress bait protein expression (Grefen et al. 2009). Under stringent selection conditions with 50 or 500 μM methionine, cell growth was observed in yeast co-expressing DRP1A and SEIPIN1, but not in the empty vector control or in yeast co-expressing the DRP1A^K47E^ mutant and SEIPIN1 (Supplementary Figure S7). These results support a direct interaction between DRP1A and SEIPIN1, which can be disrupted by the K47E mutation in DRP1A. In contrast, only weak cell growth was observed in yeast co-expressing either DRP1A or DRP1A^K47E^ with LDIP (Supplementary Figure S7), which may be attributable to the absence of LEC2 and/or other plant-specific factors needed for interaction in yeast cells.

### DRP1A partially reverses the LD and ER phenotypes induced by ectopic expression of Arabidopsis SEIPIN1 in *N. benthamiana* leaves

Because DRP1A is required for LD biogenesis and interacts with both SEIPIN1 and LDIP, we hypothesized that DRP1A may participate in LD biogenesis by influencing the functions of SEIPIN1 and LDIP. To explore the functional relationship between DRP1A and SEIPIN1, we investigated whether DRP1A could influence the LD and ER phenotypes induced by transient expression of Arabidopsis SEIPIN1 in *N. benthamiana* leaves, which induced the formation of large LDs and reorganized the reticular ER network into discrete, aggregated structures associated with these large-sized LDs (Cai et al. 2015). As shown in the confocal images in Figure 6A and quantified in Figure 6B and 6C, ectopic expression of SEIPIN1 promoted the accumulation of numerous large LDs, compared with control leaf cells, which contained few LDs. On the other hand, co-expression of SEIPIN1 with DRP1A resulted in an increase in the formation of smaller normal-sized LDs compared with expression of SEIPIN1 alone (Figure 6). Co-expression of the DRP1A^K47E^ mutant, however, did not substantially alter the SEIPIN1-induced LD phenotype (Figure 6).

**Figure 6.**
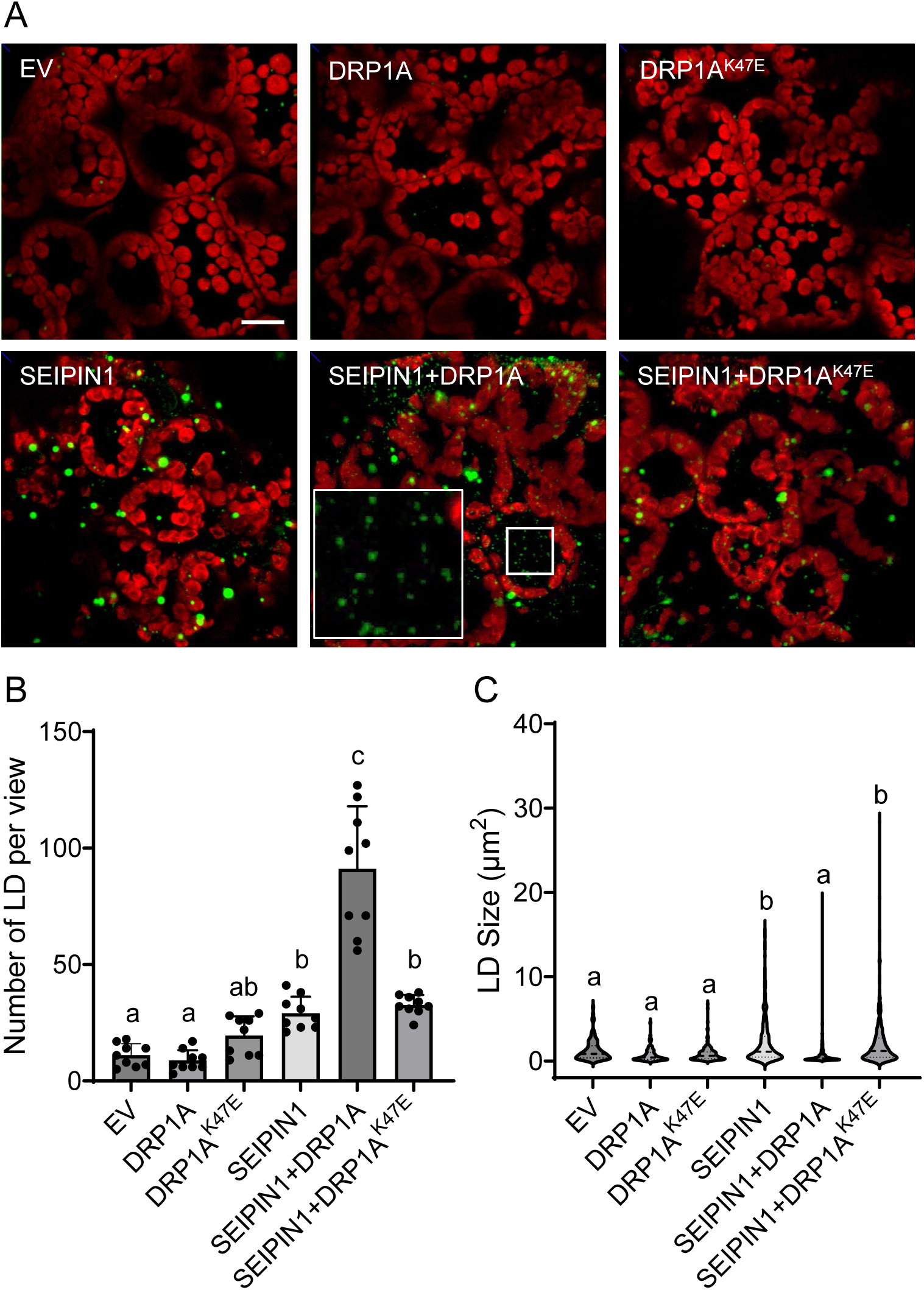
Influence of DRP1A on the SEIPIN1-induced LD phenotype in *N. benthamiana* leaves. (A) Representative confocal microscopy images of *N. benthamiana* leaves transiently expressing Arabidopsis DRP1A or DRP1A^K47E^ in the absence or presence of SEIPIN1. The viral protein P19 was included in all samples to suppress transgene silencing. Leaf samples were imaged 5 d post infiltration. LDs (green) were visualized by staining with BODIPY. Red color indicates chloroplast autofluorescence. Images are maximum projections of z-stack series. Scale bar = 20 µm. EV, empty vector. (B) Quantification of LD numbers in infiltrated leaves shown in (A). LD number was quantified from nine z-stack series obtained from three independent infiltrations for each treatment. Data are presented as mean number of LDs per view ±SD (n = 9). Different letters indicate significant differences among treatments at *P* < 0.05 as determined by one-way ANOVA and Tukey’s multiple comparisons test. (C) Quantification of LD size in infiltrated leaves shown in (A). LD size was measured as the area of BODIPY-stained fluorescent puncta. Values shown in violin plots were obtained from more than 80 LDs across nine z-stack series from three independent infiltrations for each treatment. Different letters indicate significant differences among treatments at *P* < 0.05 as determined by one-way ANOVA and Tukey’s multiple comparisons test.

To further determine whether the effect of DRP1A on LD size was specific to SEIPIN1, we tested whether DRP1A could reverse the large LD phenotype induced by expression of mouse (*Mus musculus*) diacylglycerol O-acyltransferase 2 (MmDGAT2) in *N. benthamiana* leaves. Consistent with our previous observations, ectopic expression of MmDGAT2 in *N. benthamiana* leaves resulted in accumulation of large sized LDs (Supplementary Figure S8) (Cai et al. 2019). Co-expression of MmDGAT2 with either DRP1A or the DRP1A^K47E^ mutant did not alter the LD phenotype induced by MmDGAT2 (Supplementary Figure S8). Together, these results suggest that the effect of DRP1A on LDs is dependent on SEIPIN1 and not just dependent on large-sized LDs.

We next assessed ER morphology under the same conditions. Consistent with previous observations by (Cai et al. 2015), the ER in *N. benthamiana* leaf cells ectopically expressing SEIPIN1 was reorganized into discrete structures associated with GFP-SEIPIN1 and LDs (Figure 7). By contrast, co-expression of DRP1A with SEIPIN1 largely restored the reticular ER morphology and resulted in the formation of many small LDs, whereas the DRP1A^K47E^ mutant failed to reverse the SEIPIN1-induced ER reorganization (Figure 7). Thus, DRP1A, but not the DRP1A^K47E^ mutant, can at least partially reverse both the LD and ER phenotypes induced by SEIPIN1 overexpression in *N. benthamiana* leaves. These findings suggest that DRP1A and SEIPIN1 proteins act together to promote the formation of many small LDs and further supports a functional role for DRP1A in regulating SEIPIN-dependent LD biogenesis.

**Figure 7.**
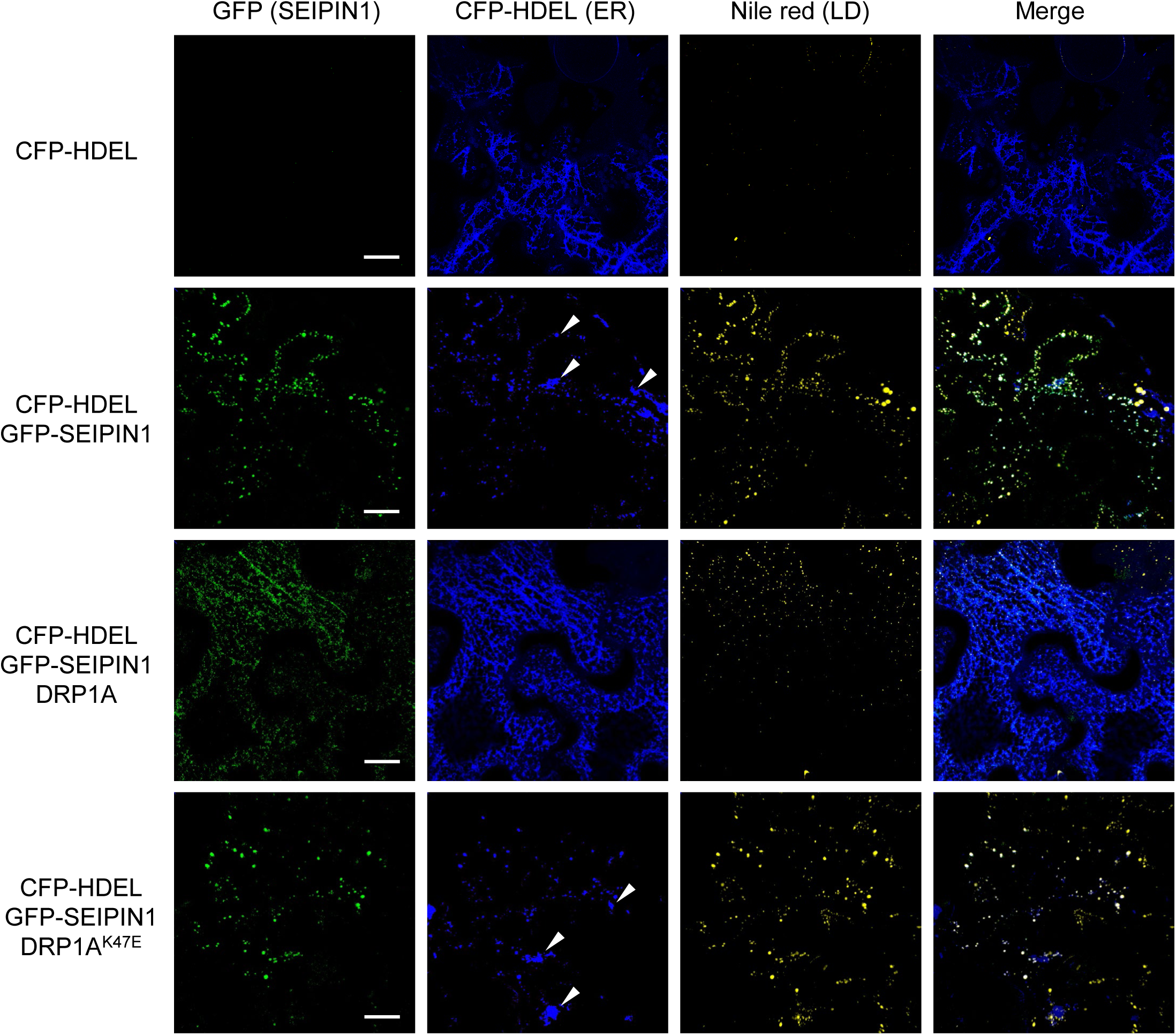
Influence of DRP1A on the SEIPIN1-induced ER phenotype in *N. benthamiana* leaves. ER structure was visualized using CFP fused to an N-terminal Kar2 signal peptide and a C-terminal ER retrieval signal (HDEL), shown in blue. SEIPIN1 (green) and LDs (yellow) were visualized using an N-terminal GFP tag and Nile red staining, respectively. Leaf samples were imaged 5 d post infiltration. Images are maximum-intensity projections of z-stacks. Arrowheads indicate representative aggregated ER structures associated with LDs. Scale bars = 20 µm.

### DRP1A promotes the dissociation of LDIP from the ER during LD biogenesis

To investigate the functional relationship between DRP1A and LDIP, we sought to determine whether DRP1A influences the subcellular dynamics of LDIP during LD formation. Previous studies have suggested that LDIP is initially recruited to the ER by SEIPIN during the early stages of LD biogenesis, and as TAG accumulates, LDIP dissociates from the ER and redistributes to the LD surface, where it may contribute to subsequent LD growth and formation of cytoplasmic LDs (Pyc et al. 2017b; Pyc et al. 2021). We therefore asked whether DRP1A plays a role in the redistribution of LDIP from the ER to LDs. To test this, we examined the subcellular localization of mCherry-tagged LDIP in *N. benthamiana* leaf cells expressing LDIP alone or co-expressing LDIP with SEIPIN1, with SEIPIN1 and DRP1A, or with SEIPIN1 and the DRP1A^K47E^ mutant. Consistent with previous studies (Pyc et al. 2017b; Pyc et al. 2021), mCherry-LDIP predominantly localized to LDs when expressed alone, whereas co-expression with SEIPIN1 resulted in the retention of LDIP at the reorganized ER structures (Figure 8). Intriguingly, co-expression of LDIP and SEIPIN1 along with DRP1A restored the predominant localization of LDIP to many small LDs, whereas the DRP1A^K47E^ mutant failed to restore LDIP localization to LDs (Figure 8). These results suggest that DRP1A helps to facilitate the dissociation of LDIP from SEIPIN1 at the ER and the subsequent movement of LDIP to LDs.

**Figure 8.**
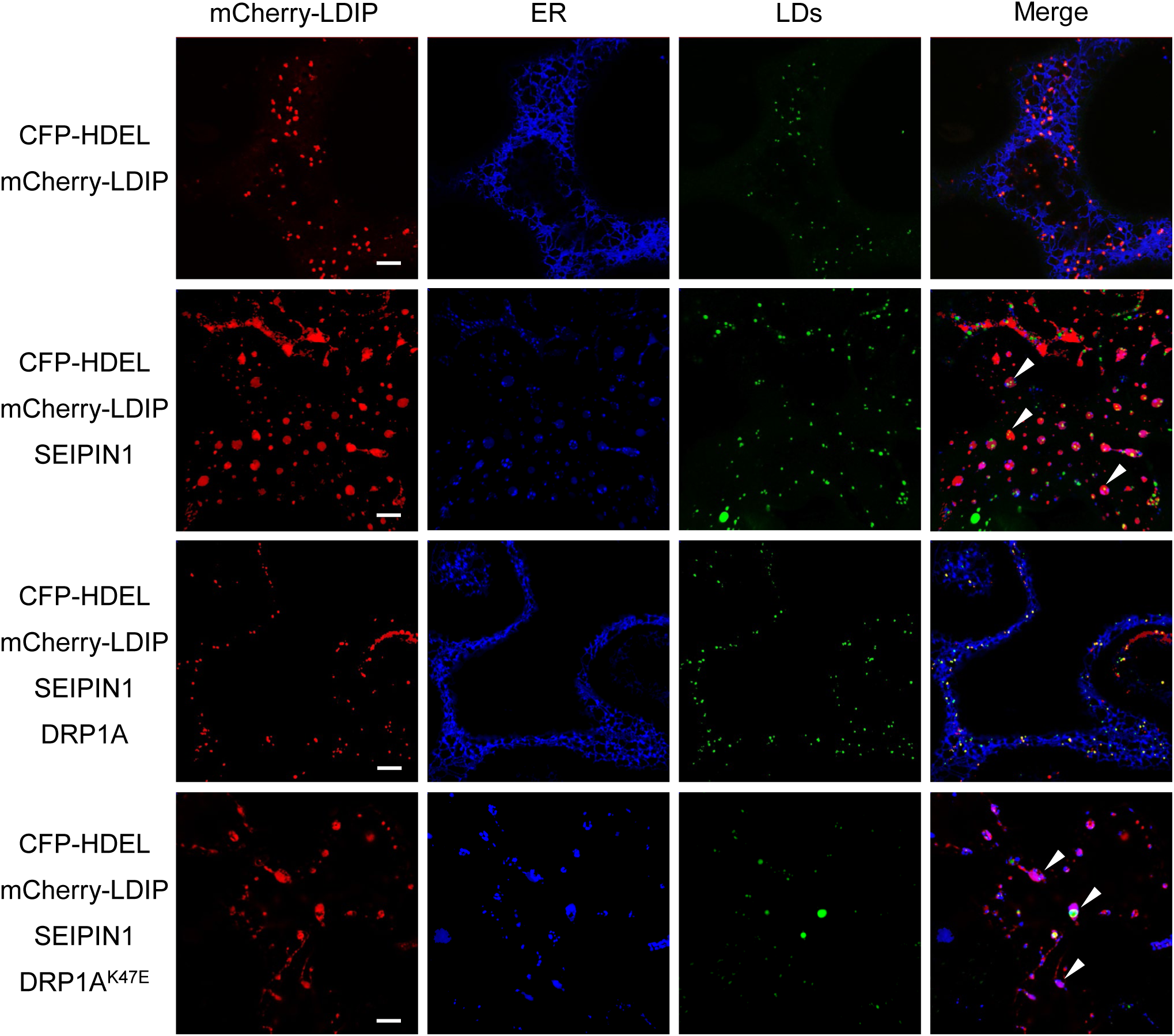
Influence of DRP1A on the dissociation of LDIP from the ER in *N. benthamiana* leaves. LDIP (red), the ER (blue), and lipid droplets (LDs; green) were visualized using an mCherry tag, CFP-HDEL, and BODIPY staining, respectively. SEIPIN1 was used to recruit LDIP to the ER. The subcellular localization of LDIP was examined in the presence or absence of DRP1A, as indicated by the labels. Leaf samples were imaged 5 d post infiltration. Images are maximum-intensity projections of z-stacks. Arrowheads indicate representative aggregated ER structures that overlap with LDIP and are associated with nascent LDs. Scale bars = 5 µm.

### Arabidopsis *drp1a* mutants exhibit increased seed weight and reduced seed oil content

The pronounced disruption of LD morphology in *drp1a* mutant seeds (Figure 2) prompted us to ask whether loss of DRP1A affects seed development and oil accumulation in Arabidopsis. A previous study reported defects in Arabidopsis seed development in *drp1a* mutants, including the formation of twisted embryos (Kang et al. 2001). Consistent with these findings, we observed a similar shrunken-seed phenotype in *drp1a* mutants (Figure 9A). Somewhat surprisingly, compared with wild-type seeds, *drp1a* mutants exhibited significantly increased individual seed weight (Figure 9B). Further analysis of seed oil content showed that the percentage of oil in *drp1a* seeds was significantly reduced compared with that in wild-type seeds (Figure 9C). However, because of the increased seed weight, the oil content on a per-seed basis was not significantly different between *drp1a* mutants and wild-type plants in the Col-0 background (Figure 9D). Notably, unlike *drp1a* mutants, the *seipin1/2/3* mutant did not exhibit significant changes in seed morphology, seed weight, or oil percentage, despite showing similar aberrant LD morphology in seeds. Together, these results indicate that the altered seed morphology, increased seed weight, and reduced oil percentage observed in *drp1a* mutants are unlikely to result from defects in LD biogenesis alone and may represent disruptions in additional processes affected by the loss of *DRP1A* function.

**Figure 9.**
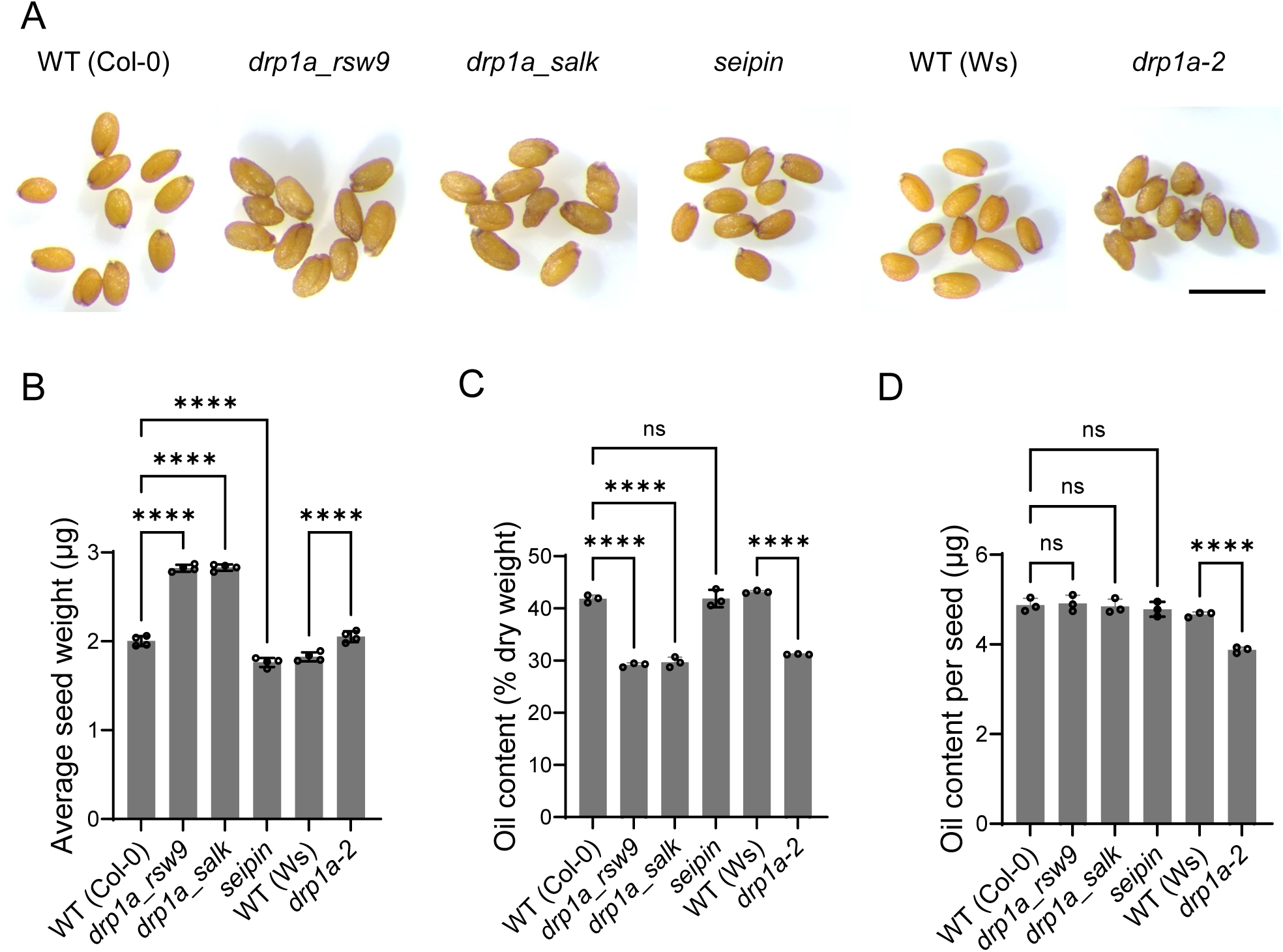
Effects of *DRP1A* disruption on seed weight and seed oil content in Arabidopsis. (A) Representative images of mature, dry seeds from Arabidopsis *drp1a* mutant lines. Scale bar = 1 mm. (B) Average seed weight of the Arabidopsis lines shown in (A). Data are presented as means ± SD of seeds harvested from four independent plants. (C, D) Oil content in dry seeds reported as a percentage of seed dry weight (C) and as the amount of oil per seed (D). Data are presented as means ± SD from three independent batches of seeds harvested from different plants. Asterisks in (B), (C) and (D) indicate significant differences between WT and mutant lines at *P* < 0.0001, as determined by one-way ANOVA and Šídák’s multiple comparisons test.

### Disruption of DRP1A delays LD mobilization and impairs post-germinative seedling establishment

LDs stored in seeds are mobilized to provide carbon and energy for seed germination and post-germinative seedling establishment. We therefore asked whether the aberrant LD morphology observed in *drp1a* mutant seeds affects LD mobilization, seed germination, and seedling establishment. To address this, Arabidopsis seeds were sown on ½ MS medium with or without sucrose and germinated in the dark. Germination rates were monitored, LD morphology was examined at 1, 2, and 4 days post initiation of germination (dpi), and hypocotyl length was measured at 3 and 4 dpi.

No significant differences in Arabidopsis seed germination percentages were observed between *drp1a* mutants and their corresponding wild-type plants under either sucrose-free or sucrose-supplementing conditions (Supplementary Figure S9), indicating that disruption of DRP1A does not affect events associated with seed germination per se. Numerous large LDs were present in seedlings of both *drp1a* and *seipin1/2/3* mutants at 1 and 2 days post initiation of germination, and LDs were mostly mobilized by 4 days in both mutants and wild-type seedlings (Figure 10A; Supplementary Figure S10). These results indicate that disruption of either DRP1A or SEIPIN causes a modest delay in LD mobilization but does not prevent the eventual mobilization of LDs.

**Figure 10.**
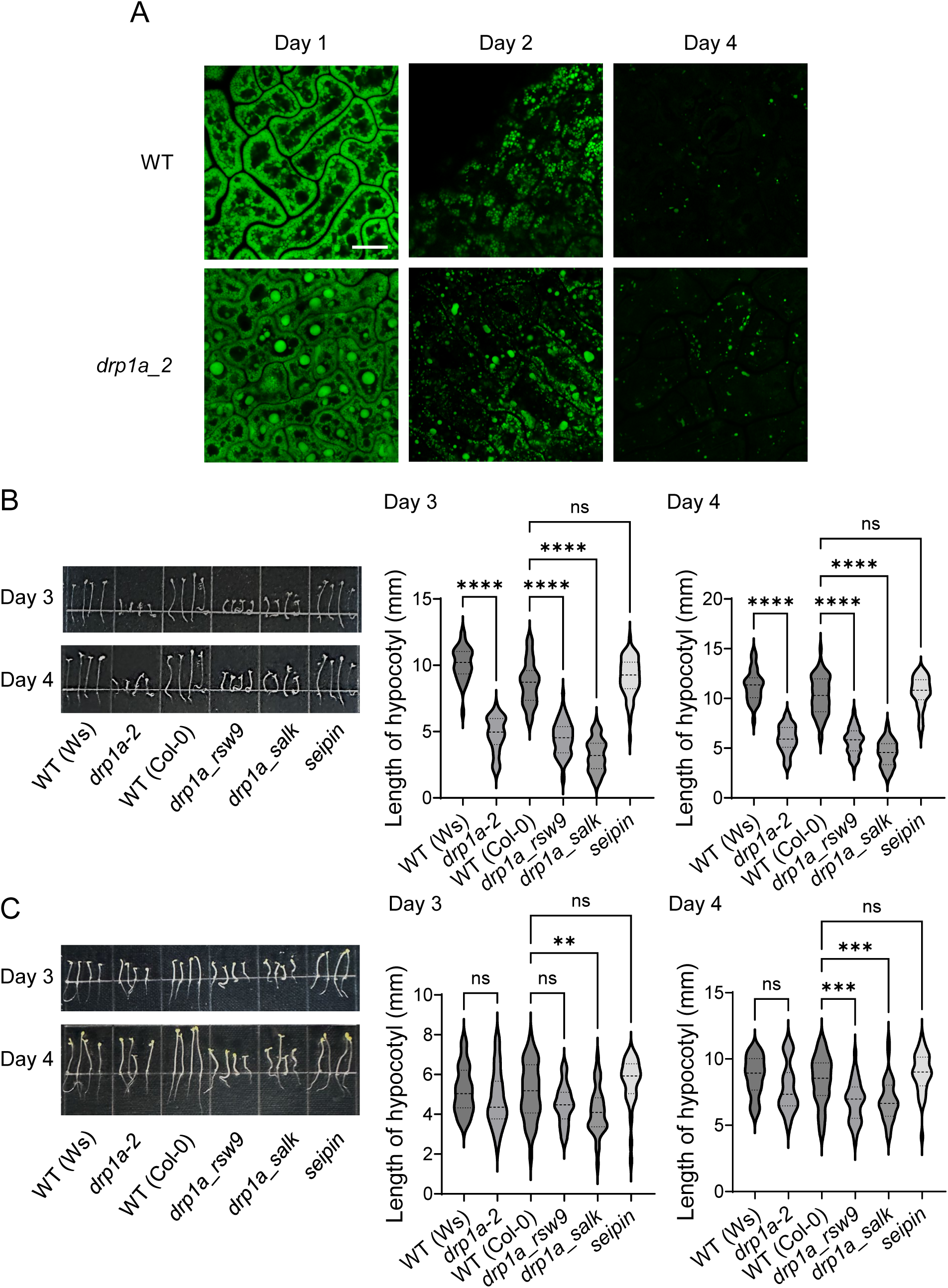
Effects of *DRP1A* disruption on LD mobilization and post-germinative growth. (A) Representative confocal microscopy images of LDs in wild-type and *drp1a* mutant seedlings at 1, 2, and 4 days after the initiation of germination. LDs were visualized by BODIPY staining and are shown as green. Scale bar = 10 µm. (B, C) Analysis of post-germinative growth of seedlings grown on ½ MS medium without sucrose (B) or supplemented with 1% sucrose (C). Seedlings were imaged and analyzed at 3 and 4 days after the initiation of germination. The length of each grid square is 13 mm. Hypocotyl lengths were measured in more than 30 seedlings for each line, and the data are plotted in the graph on the right. Asterisks indicate significant differences between WT and mutant lines, as determined by one-way ANOVA and Šídák’s multiple comparisons test. **, ***, and **** indicate P < 0.01, 0.001, and 0.0001, respectively. ns, not significant.

When Arabidopsis seedlings were grown on sucrose-free medium, defects on post-germinative growth were observed in *drp1a* mutants. At 3 and 4 dpi, *drp1a* seedlings were smaller and had significantly shorter hypocotyls than their corresponding wild-type seedlings (Figure 10B). Notably, seedling growth was not affected by disruption of SEIPINs (Figure 10B), despite the presence of enlarged LDs in seeds and germinating seedlings of the *seipin1/2/3* mutant (Figure 2A; Figure 10A). Thus, the impaired seedling establishment of *drp1a* mutants is unlikely to result solely from their altered LD morphology.

When Arabidopsis seedlings were grown on medium supplemented with 1% (w/v) sucrose, the growth defect of *drp1a* seedlings was substantially alleviated, although seedlings from some mutant lines remained smaller and had shorter hypocotyls than wild-type seedlings (Figure 10C). These results indicate that the delayed post-germinative growth of *drp1a* mutants is at least partially attributable to limited carbon and energy availability. However, because *seipin* mutants with similar LD defects did not display impaired seedling growth (Figure 10B and 10C), the growth defects in *drp1a* mutants cannot be explained entirely by their altered LD morphology. Instead, functions of DRP1A beyond its role in LD biogenesis may also contribute to post-germinative seedling establishment, but this remains to be investigated.

## Discussion

Over the past decade, an expanding inventory of LD-related proteins has substantially advanced our understanding of LD biogenesis, dynamics, and functions in plants (Cai and Horn 2025). Among these proteins, SEIPIN and LDIP have emerged as core components of the LD biogenesis machinery (Cai et al. 2015; Pyc et al. 2017b; Pyc et al. 2021). As such, the current working model for LD biogenesis in plant cells (Guzha et al. 2023) involves SEIPIN oligomers and LDIP forming a complex at ER subdomains that are enriched in TAG, providing a hydrophobic pocket to accommodate TAG accumulation and to initiate LD biogenesis. As more TAG accumulates, LDIP redistributes from the ER to the growing LD surface, a process that is thought to facilitate the proper growth and maturation of LDs. Here, we demonstrate that DRP1A, a protein that has been shown to function in plasma membrane and cell plate membrane dynamics required for plant growth and development, functions with both SEIPIN and LDIP to modulate LD biogenesis in plant cells. These findings extend our current understanding of the cellular machinery for LD biogenesis and suggest a potential connection between LD biogenesis and broader cellular processes.

### DRP1A interacts with SEIPIN1 and LDIP at ER-microtubule contact sites in a LEC2-dependent manner

The interactions of DRP1A with SEIPIN1 and LDIP are supported by complementary protein-protein interaction assays, including co-immunoprecipitation, BiFC, and Y2H. Endogenous DRP family proteins from *N. benthamiana* were identified in co-immunoprecipitation samples using Arabidopsis SEIPIN1 or LDIP as bait, but their association with these proteins was differentially affected by expression of LEC2 (Figure 1A; supplementary Data Set S1). BiFC assays using Arabidopsis DRP1A, SEIPIN1, and LDIP provided further evidence that DRP1A interacts with SEIPIN1 and LDIP in a LEC2-regulated manner. In the absence of LEC2, DRP1A preferentially associated with SEIPIN1, as indicated by the strong BiFC signal detected in cells expressing the DRP1A-SEIPIN1 combination and the greater abundance of DRP proteins co-purified with SEIPIN1 compared with LDIP (Figures 1A and 4). The presence of LEC2 shifted the interaction toward LDIP, as indicated by BiFC signals detected with the DRP1A-LDIP combination and enrichment of DRP proteins in LDIP pull-down samples (Figures 1A and 5). Further, the strong interaction between SEIPIN1 and DRP1A detected in the Y2H assay, as evidenced by yeast cell growth under high-methionine conditions that repress bait protein expression, supports a direct interaction between these proteins (Supplementary Figure S7). On the other hand, the relatively weaker yeast cell growth observed with DRP1A and LDIP relative to the DRP1A and SEIPIN in the Y2H assay may reflect the absence of LEC2 and/or other plant-specific factors needed for interaction in yeast cells (Supplementary Figure S7).

Previous studies have shown that expression of Arabidopsis LEC2 in leaf tissues activates the expression of seed-specific genes and consequently stimulates TAG biosynthesis (Andrianov et al. 2010; Petrie et al. 2010; Santos Mendoza et al. 2005). The reciprocal effects of LEC2 on DRP1A interaction with SEIPIN1 and LDIP (Figures 1A, 4, and 5) raise the possibility that the association of DRP1A with SEIPIN1 and LDIP occurs at distinct stages of LD biogenesis and is influenced by the cellular availability of TAGs. In *N. benthamiana* leaves, where TAG levels are low, DRP1A may preferentially associate with SEIPIN during the initiation of LD biogenesis. However, the limited availability of TAG may restrict the subsequent growth and maturation of nascent LDs, thereby limiting the interaction between DRP1A and LDIP. When LEC2 is expressed in *N. benthamiana* leaves, enhanced TAG biosynthesis promotes rapid TAG accumulation within nascent LDs, allowing LDs to grow and mature and favoring the interaction between DRP1A and LDIP. Nevertheless, we cannot exclude the possibility that the differential association of DRP1A with LDIP is mediated by LEC2-induced protein factors. However, because genes encoding LD-associated proteins are not significantly upregulated by LEC2 (Feeney et al. 2013; Kim et al. 2013), it is less likely that DRP1A interacts with LDIP through other LEC2-induced LD proteins.

DRP1A has been reported to localize to the plasma membrane of newly formed and mature root cells, cell plates of dividing cultured cells, and microtubules in cultured Arabidopsis cells and tobacco suspension cultured cells (Hong et al. 2003b; Kang et al. 2001; Kang et al. 2003; Sawa et al. 2005). Consistent with the previously reported association of DRP1A with microtubules, our data showed that GFP-DRP1A formed filamentous-like structures that generally overlapped with a microtubule marker in *N. benthamiana* leaf cells, and the addition of LEC2 did not seem to alter this subcellular distribution of GFP-DRP1 (Figure 3). Although DRP1A, SEIPIN, and LDIP localize to different subcellular compartments, DRP1A showed partial colocalization with both proteins when co-expressed in *N. benthamiana* leaves (Figure 3). Further, as shown by the BiFC assay results in Figure 4 and Figure 5, the BiFC puncta corresponding to SEIPIN1-DRP1A and LDIP-DRP1A interactions overlapped with both ER and microtubule markers and were frequently associated with LDs. Together, these BiFC and subcellular localization data suggest that DRP1A interacts with SEIPIN and LDIP at ER-microtubule contact sites that may be specialized for LD biogenesis.

Previous studies of dynamin proteins have shown that mutation of the conserved lysine residue at position 47 within the GTPase domain of Arabidopsis DRP1A reduces its GTPase activity, and mutation of the corresponding residue in rat dynamin causes a dominant negative effect on its function in endocytosis (Herskovits et al. 1993; Yan et al. 2011). Our results indicated that the K47E mutation in Arabidopsis DRP1A disrupted its interactions with SEIPIN1 and LDIP (Figures 4 and 5), suggesting that this conserved residue within the GTPase domain is important for DRP1A interaction with SEIPIN and LDIP. However, because the DRP1A^K47E^ mutant formed punctate structures that no longer associated with microtubules, we cannot determine whether GTPase activity is directly required for these interactions or whether the K47E mutation indirectly disrupts the interactions by altering DRP1A localization, structure, and/or polymerization.

### Does DRP1A organize SEIPIN-mediated LD forming sites at the ER along microtubules?

In a previous study, we found that ectopic expression of Arabidopsis SEIPIN1 in *N. benthamiana* leaves resulted in formation of large LDs and reorganization of the ER into discrete regions associated with LDs (Cai et al. 2015). We proposed that overexpressed SEIPIN1 may titrate out protein factors (like DRP1A) and TAGs that are limiting in leaf cells but are required for proper formation of cytoplasmic LDs, thereby causing aggregation of SEIPIN-mediated LD-forming sites and nascent LDs within the ER. Here, we show that co-expression of DRP1A with SEIPIN1 partially reversed both the LD and ER phenotypes induced by ectopically expressed SEIPIN1, resulting in more normal-sized LDs and restoration of the normal reticular ER structure (Figures 6 and 7). These observations suggest that DRP1A may be limiting during SEIPIN1 overexpression and may function by alleviating the aggregation of SEIPIN-mediated LD forming sites at the ER. Notably, DRP1A did not alter the large LD phenotype induced by expression of MmDGAT2 in *N. benthamiana* leaves (Supplementary Figure S8), indicating that DRP1A does not simply restrict LD size but may instead influence SEIPIN-dependent LD biogenesis. Notably, a previous study of DRPs during cytokinesis in Arabidopsis suggests that DRP1A may serve as an anchor for Golgi-derived vesicles at microtubules, thereby directing vesicle trafficking toward the developing cell plate (Hong et al. 2003b). Our findings that DRP1A alleviates SEIPIN-induced aggregation of ER and LDs and interacts with SEIPIN at ER-microtubule contact sites suggest a similar role for DRP1A in LD biogenesis. In particular, DRP1A may couple SEIPIN-organized ER-LD junctions to microtubules and thereby spatially organize SEIPIN-mediated LD-forming sites at the ER along microtubules, preventing the excessive clustering of nascent LDs within the ER and facilitating proper LD formation. Consistent with this hypothesis, LD clusters are observed in developing seeds of *drp1a* mutants (Figures 2B and 2C), suggesting that loss of DRP1A disrupts the spatial organization of LD biogenesis. A similar connection between the cytoskeleton and LD biogenesis has been reported in human cells, where fat storage-inducing transmembrane protein 2 (FIT2) interacts with the cytoskeletal protein septin 7 to modulate LD biogenesis (Chen et al. 2021). Neither FIT2 nor septin 7 has an obvious homolog in vascular plants. However, when ectopically expressed in plant cells, FIT2 can sequester TAGs within the ER and promote LD biogenesis, similar to its function in animal cells (Cai et al. 2017). Together, our findings and other studies support a role(s) for the cytoskeleton in LD biogenesis, although the molecular mechanisms underlying this association may differ between plant and animal systems.

### DRP1A influences the dynamic subcellular localization of LDIP

LDIP has been shown to interact with both ER-localized SEIPIN and LD-associated LDAP in plant cells, suggesting that its subcellular localization is dynamically regulated during LD biogenesis (Pyc et al. 2017b; Pyc et al. 2021). When expressed alone, LDIP predominantly localized to LDs, while co-expression with SEIPIN resulted in its retention at the ER, likely due to interactions between SEIPIN and LDIP (Pyc et al. 2021). This dynamic distribution of LDIP, which appears to be influenced by the relative abundance of SEIPIN, may reflect a transition between distinct stages of LD biogenesis. That is, LDIP may interact with SEIPIN at the ER during the initiation of LD formation and subsequently redistribute to the cytoplasmic surface of nascent LDs, where its interaction with LDAP facilitates LD growth and maturation. Consistent with these previous findings, we observed predominantly LD localization for LDIP when it was expressed alone and its retention at reorganized ER structures upon SEIPIN co-expression (Figure 8). Intriguingly however, co-expression of DRP1A with SEIPIN and LDIP restored the predominant localization of LDIP to LDs, while the DRP1A^K47E^ mutant failed to do so (Figure 8), indicating that functional DRP1A counteracted the ER retention of LDIP induced by excess SEIPIN. However, whether DRP1A promotes the redistribution of LDIP from the ER to LDs by alleviating SEIPIN-induced aggregation of ER and nascent LDs or through interactions with LDIP remains to be determined. It is also worth noting that the ability of DRP1A to promote LDIP redistribution from the ER to LDs does not necessarily indicate that DRP1A is required for LDIP targeting to LDs, as LDIP may be targeted to LDs through other mechanisms, such as its interaction with LDAP (Pyc et al. 2017b; Pyc et al. 2021). Nevertheless, our findings suggest that DRP1A contributes to the dynamic subcellular distribution of LDIP and may thereby play a role in facilitating LD growth and maturation.

### The seed phenotype and impaired seedling growth in *drp1a* mutants are not entirely attributable to defects in LD biogenesis

Previous characterization of *drp1a* mutants has shown that loss of DRP1A function results in shriveled seeds and arrested or impaired post-germinative seedling growth (Collings et al. 2008; Ekanayake et al. 2021; Kang et al. 2001). Consistent with these observations, all three *drp1a* mutant lines examined in this study exhibited a shrunken-seed phenotype, significantly reduced seed oil percentage, and reduced hypocotyl elongation under sucrose-free conditions (Figures 9 and 10). Despite the reduction in seed oil percentage, total oil content on a per-seed basis was not significantly different from that of wild-type seeds, due to the increased seed weight of the mutants (Figure 9), suggesting that the reduced oil percentage may result from altered accumulation of other seed storage components rather than a reduction in storage lipid production. Moreover, the *seipin1/2/3* mutant, which exhibited LD defects similar to those observed in *drp1a* mutants, did not display comparable changes in seed morphology, seed weight, or oil percentage (Figures 2 and 9), which argues that the seed phenotypes of *drp1a* mutants are unlikely to be a direct consequence of impaired LD biogenesis.

It has also been shown previously that the arrested seedling growth of *drp1a-2* mutant could be rescued by sucrose supplementation (Kang et al. 2001). Our results similarly showed that sucrose supplementation largely alleviated the hypocotyl elongation defects in all three *drp1a* mutant lines (Figure 10), indicating that energy and carbon availability may contribute to the impaired seedling growth phenotype. Because seed LDs serve as major reservoirs of carbon and energy during germination and early seedling establishment, we asked whether the growth defects in *drp1a* mutants could result from impaired LD mobilization. Although LD mobilization was modestly delayed in both *drp1a* and *seipin* mutants, LDs were ultimately depleted in all mutants by 4 days post initiation of germination, and importantly, *seipin* mutants did not exhibit the growth defect observed in *drp1a* seedlings (Figure 10; Supplementary Figure S10). These observations suggest that the seedling growth phenotype in *drp1a* mutants cannot be explained solely by altered LD morphology or delayed LD mobilization. Instead, the phenotype may be associated with the reduced proportion of oil and/or alterations in other seed storage components, which could affect the availability of carbon and energy during post-germinative seedling establishment.

### Proposed role of DRP1A in modulating LD biogenesis in plant cells

Dynamin and DRPs in animal cells have established roles in membrane tubulation and scission and are therefore involved in diverse cellular processes, including vesicle budding, organelle division, and cytokinesis (Praefcke and McMahon 2004; Ramachandran and Schmid 2018). Disruption of DRP1 in mammalian cells results in the formation of enlarged LDs and retention of nascent LDs within the ER (Li et al. 2020; Li et al. 2024), which resembles the LD aggregates observed in seeds of Arabidopsis *drp1a* mutants in this study (Figure 2). Moreover, the ability of DRP1A to alleviate the SEIPIN-induced aggregation of ER regions associated with nascent LDs suggests that DRP1A may have a function analogous to that of mammalian DRP1 in regulating LD biogenesis. Notably, although mammalian and plant DRP1 proteins are evolutionarily related members of the dynamin superfamily, their functions have diverged, with mammalian DRP1 mediating mitochondrial and peroxisomal division (performed by plant DRP3A/B), whereas plant DRP1 regulates cell expansion, cell plate maturation during cytokinesis, and clathrin-mediated endocytosis (Bednarek and Backues 2010; Ramachandran and Schmid 2018). Arabidopsis DRP1A is a plant-specific dynamin that lacks the pleckstrin homology (PH) domain and proline/arginine-rich domain (PRD) found in mammalian dynamins and in Arabidopsis DRP2B (Bednarek and Backues 2010; Ramachandran and Schmid 2018). Previous studies have shown that DRP1A interacts with DRP2B to promote endocytosis in Arabidopsis, suggesting that these proteins may have complementary functions in endocytic vesicle formation (Ekanayake et al. 2021; Fujimoto et al. 2010). Notably, proteins of the DRP2 subfamily were also identified in our protein samples co-immunoprecipitating with SEIPIN1 and LDIP (Figure 1; Supplementary Data Set S1). Although loss-of-function mutants of DRP2 subfamily members (i.e., *drp2a* and *drp2b*) did not exhibit an apparent LD phenotype in seeds (Supplementary Figure S3), DRP2 proteins may function redundantly or cooperatively with DRP1A at particular stages of LD biogenesis, potentially the release of LDs from the ER into the cytoplasm. It remains to be determined whether DRP1A alone or together with DRP2B function at ER-LD junctions to mediate LD scission from the ER in a manner analogous to vesicle scission.

Overall, the data presented in this study are consistent with a model in which DRP1A functions together with SEIPIN and LDIP to modulate LD biogenesis in plant cells. As discussed above, DRP1A may act sequentially with SEIPIN and LDIP at distinct stages of LD biogenesis, consistent with the reciprocal effects of LEC2 on interactions of DRP1A with SEIPIN and LDIP and with the ability of DRP1A to promote the redistribution of LDIP from the ER to LDs, a process associated with the progression from LD initiation to subsequent growth and maturation (Figure 11A). In this model, SEIPIN and LDIP form a complex at ER regions accumulating TAG, establishing LD-forming sites at the ER, and initiating LD biogenesis. DRP1A interacts with the SEIPIN/LDIP complex, associating the LD-forming sites with microtubules and organizing their spatial distribution along microtubules. In this way, DRP1A may limit excessive aggregation of nascent LDs and promote their proper emergence from the ER. As TAG continues to accumulate within nascent LDs, DRP1A facilitates the redistribution of LDIP from the ER to the cytoplasmic surface of growing LDs, thereby supporting the directional growth and eventual dissociation of LDs from the ER. It is likely that the dynamics of this process rely on a cycle of GTP binding and hydrolysis, because the dominant negative DRP1A mutant K47E is nonfunctional in alleviating ER aggregates and releasing LDIP from the ER in *N. benthamiana* leaves ectopically expressing Arabidopsis SEIPIN1 (Figures 7 and 8). This model also provides an explanation for the LD phenotypes observed in *seipin*, *ldip*, and *drp1a* mutant seeds (Figures 2 and 11B). Loss of SEIPIN is expected to disrupt the establishment of LD-forming sites, resulting in abnormal TAG accumulation within the ER and the formation of supersized LDs. In the absence of LDIP, LD formation can still be initiated, but subsequent LD growth and maturation are impaired, leading to an increased abundance of enlarged LDs. On the other hand, loss of DRP1A does not appear to prevent LD initiation but instead disrupts the spatial distribution of LD-forming sites at the ER and their transition to subsequent stages of LD growth and dissociation, resulting in clusters of small LDs like those observed in developing seeds (Figures 2 and 11B).

**Figure 11.**
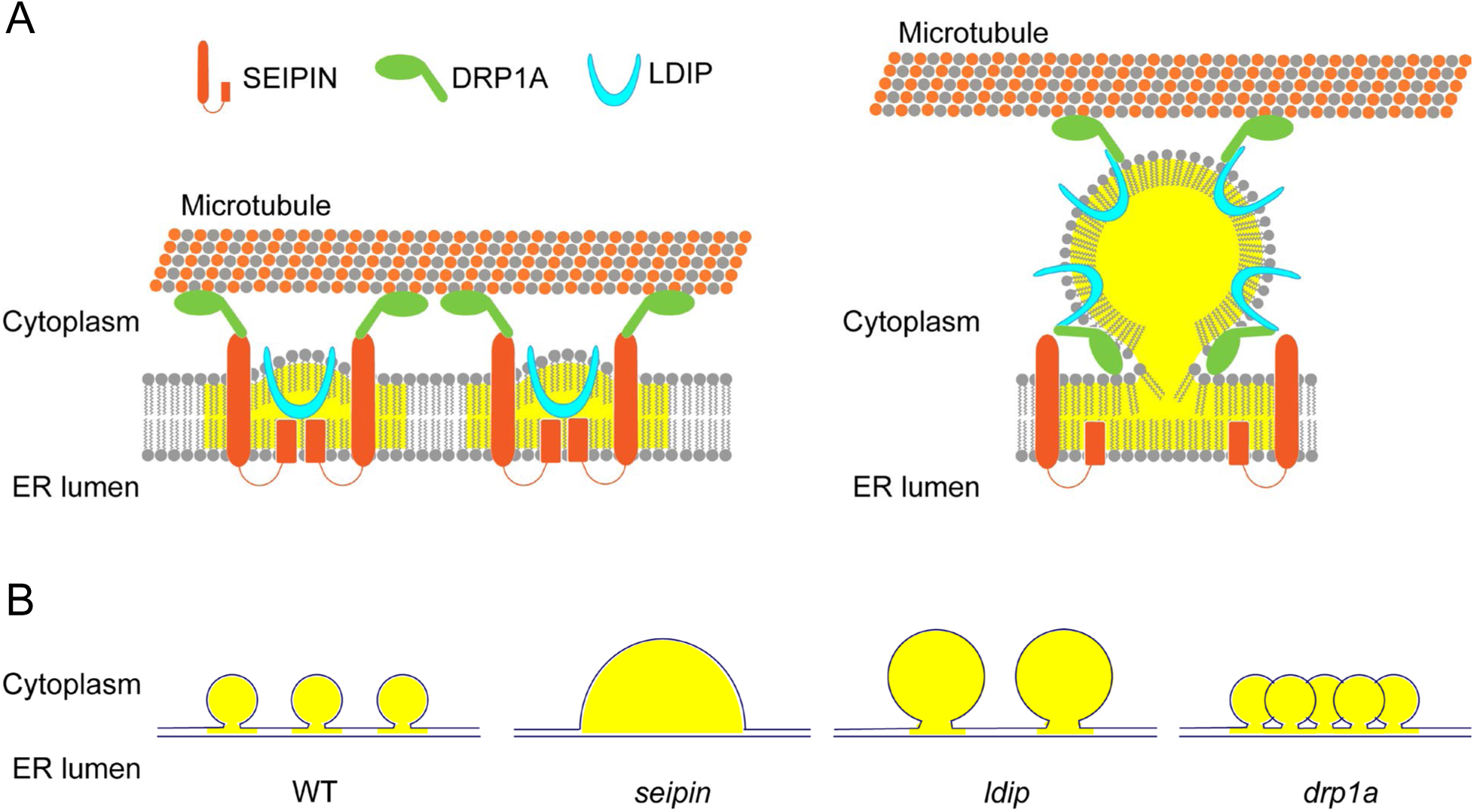
Model of the functional mechanism of DRP1A in LD biogenesis. (A) Schematic model illustrating the proposed role of DRP1A in LD biogenesis. DRP1A interacts with the SEIPIN/LDIP complex and organizes LD-forming sites along microtubules, thereby preventing the aggregation of nascent LDs within the ER membrane. As LDs grow, DRP1A facilitates the movement of LDIP from the ER to LDs, promoting the proper growth and budding of LDs into the cytoplasm. See the main text for details. The shapes of the protein schematics do not necessarily represent their structural conformations, and the contact sites shown between proteins do not necessarily indicate protein-protein interaction sites. (B) Schematics illustrating the LD phenotypes in *drp1a*, *seipin*, and *ldip* mutants. In *seipin* mutants, TAGs accumulate within the ER bilayer without proper control of LD nucleation, leading to the formation of supersized LDs. In *ldip* mutants, the growth and budding of cytosolic LDs are disrupted, resulting in an increased abundance of large LDs. In *drp1a* mutants, LD-forming sites are unevenly distributed along microtubules, leading to the aggregation of nascent LDs and the formation of LD clusters and enlarged LDs.

Taken together, our findings suggest that LD biogenesis is not solely an ER-localized process but instead requires coordination of multiple cellular components and organelles. DRP1A may contribute to this coordination by linking SEIPIN/LDIP-mediated LD biogenesis with the microtubule network, providing a potential mechanism for the proper spatial and temporal progression of LD biogenesis.

## Methods

### Plant materials, growth conditions, and genotyping

*Nicotiana benthamiana* plants used for transient expression experiments were grown in soil at 26 °C under a 16h light/8h dark photoperiod with a light intensity of 50 µE·m^-2^·s^-1^. *Arabidopsis thaliana* plants used in this study were surface sterilized with 70% ethanol followed by 20% bleach, sown on half-strength Murashige and Skoog (½ MS) medium, and stratified at 4°C in the dark for 3 d. Stratified seeds were subsequently transferred to a growth chamber at 22 °C for germination. Unless otherwise indicated in the figure legends, ½ MS medium was supplemented with 1% (w/v) sucrose. Sucrose-free MS medium was used for LD mobilization experiments and for selected germination and seedling growth analyses. Seeds used for LD mobilization, germination, and seedling growth analyses were maintained in the dark, and plants used for other experiments were grown under a 16-h light/8-h dark photoperiod at a light intensity of 50 µE·m^-2^·s^-1^. Two-week-old Arabidopsis seedlings were transferred to soil and grown in a growth room under the same light and temperature conditions.

Both the Columbia-0 (Col-0) and Wassilewskija (WS) ecotypes of Arabidopsis were used in this study. The mutant lines analyzed include *drp1a-2* (Kang et al. 2001), *drp1a_rsw9* (rsw9-1) (Collings et al. 2008), *drp1a_salk* (SALK_069077) (Ekanayake et al. 2021), *drp1e_CS_67* (edr3-1), *drp1e_CS_41* (GK-168C11), *drp2a_S_07* (SALK_071036), and *drp2b_S13* (SALK_134887). Among these lines, *drp1a-2* is in the WS background, and all other mutant lines are in the Col-0 background. The *drp1a_salk* and *drp1a_2* mutant lines were obtained from Dr. Antje Heese’s lab at the University of Missouri-Columbia, and all other lines were obtained from the Arabidopsis Biological Resource Center (ABRC). Genotyping of the *drp1a* mutant lines was performed as previously described (Collings et al. 2008; Ekanayake et al. 2021; Kang et al. 2001). The names and sequences of primers used for genotyping are provided in Supplementary Figure S4 and Supplementary Table S1.

### Plasmid construction

To construct plasmids used for the Y2H assay in this study, the open reading frames (ORFs) of SEIPIN1, LDIP, DRP1A, and DRP1A^K47E^ were first cloned into the pDONR entry vector using BP reactions and subsequently transferred into the bait and prey destination vectors, pMetYC-Dest and pNX32-Dest, respectively. The primers used to clone SEIPIN1, LDIP, and DRP1A into entry vectors were pDONRSEI1F/pDONRSEI1R, pDONRLDIPF/pDONRLDIPR, and pDONRDRP1AF/pDONRDRP1AR, respectively. The DRP1A^K47E^ mutant was generated using PCR-fusion site-directed mutagenesis and subcloned into the entry vector using the same primer set used for wild-type DRP1A (Atanassov et al. 2009). Primer sequences are listed in Supplementary Table S1. For the BiFC assay, ORFs of SEIPIN1, LDIP, DRP1A, and DRP1A^K47E^ were amplified using the primers pairs S1B1L/S1B1R, LDIPB1L/LDIPB1R, and DRP1AB1L/DRP1AB1R, respectively (see Supplementary Table S1 for primer sequences), and cloned into the pDONR-Zeo entry vector by BP reactions. The entry clones were subsequently transferred into the destination vectors pDEST-SCYCER and pDEST-VYNER by LR recombination. To construct plant expression plasmids used for expressing DRP1A and GFP-tagged DRP1A, the DRP1A ORF was amplified from an Arabidopsis cDNA library prepared from Arabidopsis seedlings using the primer pair ADL1A3243F/ADL1A3243R13 (see Supplementary Table S1 for primer sequences). The resulting PCR products were subsequently cloned into pMDC32 and pMDC43 vectors using the *Asc*I and *Pac*I restriction sites. The plant expression plasmid encoding the microtubule marker, mCherry-MAP4, was constructed by cloning the mouse MAP4 ORF into pMDC32/ChN, which is a binary vector encoding mCherry and an adjacent 3′ in-frame cloning site (Doner et al. 2021). Other constructs used to express the ER marker (Kar2-CFP-HDEL), untagged SEIPIN1, GFP-SEIPIN1, mCherry-SEIPIN1, P19, LEC2, MmDGAT2, GFP-LDIP, and mCherry-LDIP were generated as described previously (Cai et al. 2015; Cai et al. 2019; Marc et al. 1998; Pyc et al. 2017b; Pyc et al. 2021).

### Transient expression and co-immunoprecipitation in *N. benthamiana* leaves

For transient expression in *N. benthamiana* leaves, recombinant plant expression plasmids were transformed into *Agrobacterium tumefaciens* strain, GV3101, by electroporation. *Agrobacteria* carrying appropriate binary vectors were grown at 28 °C with shaking at 250 rpm to an OD_600_ of 2, and cells were collected by centrifugation at 3,000 × *g* for 20 min. Cells were then resuspended in infiltration buffer containing 10 mM MgSO_4_, 150 µM Acetosyringone, and 10 mM MES (2-(N-morpholino)ethanesulfonic acid), pH 5.7, for infiltration of *N. benthamiana* leaves. The tomato bushy stunt virus protein P19 was included in all infiltrations to suppress transgene silencing and enhance transgene expression in *N. benthamiana* leaves (Petrie et al. 2010). Infiltrated leaves were imaged 3-5 d post infiltration, as indicated in the figure legends, using a Zeiss confocal laser-scanning microscope to visualize fluorescent proteins and LDs. Co-immunoprecipitation assays were performed with Agrobacteria-infiltrated *N. benthamiana* leaves expressing either GFP alone, GFP-LDIP, or GFP-SEIPIN1, with or without co-expression of Arabidopsis LEC2 using GFP-Trap® A beads (ChromoTek). Protein extraction, co-immunoprecipitation, and proteomic analyses were performed as previously described (Pyc et al. 2021). The complete list of proteins co-precipitated with GFP-LDIP and GFP-SEIPIN1 was previously reported (Pyc et al. 2021) and is reproduced here in Supplementary Data Set S1, and raw proteomic data have been deposited in the ProteomeXchange Consortium via the PRIDE partner repository (https://www.ebi.ac.uk/pride/) under project accession number PXD023043.

### Phylogenetic analysis

The Arabidopsis DRP homologs of the *N. benthamiana* DRPs identified in the co-immunoprecipitation assay were identified by a BLASTP search against the Arabidopsis protein database using the NbDRPs as query sequences. The polypeptide sequences of the NbDRPs and their closest Arabidopsis homologs were used for phylogenetic analysis with the web-based Phylogeny.fr platform ( https://phylogeny.fr/). The analysis pipeline was implemented in Phylogeny v2.0 (Dereeper et al. 2008). Multiple-sequence alignment was generated with Mafft v7.526 (Katoh and Standley 2013), and the alignment was trimmed using ClipKit v2.11.4 (Steenwyk et al. 2020). Phylogenetic tree inference was conducted with IQ-Tree v2.4.0 (Minh et al. 2020).

### BiFC Assays

BiFC assays were performed by co-expressing cCFP-tagged DRP1A with nVenus-tagged SEIPIN1 or LDIP in *N. benthamiana* leaves using the BiFC system described previously (Waadt et al. 2008). The DRP1A^K47E^ mutant with disrupted cellular distribution and impaired GTPase activity was fused to cCFP and used as a negative control. Transformed *N. benthamiana* leaf cells were imaged using a Zeiss confocal laser-scanning microscope. BiFC fluorescence was excited with a 488-nm laser, and emission signals were collected at 500-550 nm. BiFC fluorescence signals were quantified from z-stack series obtained from three independent experiments using ImageJ (FIJI). Colocalization of BiFC signals with fluorescent markers of microtubules (mCherry-MAP4), the ER (CFP-HDEL), or lipid droplets (LDs; stained with MDH) was quantified using the Coloc2 plugin in ImageJ (FIJI) based on the pixel-wise correlation between the two fluorescence channels using Manders’ overlap coefficients (Manders et al. 1993).

### Membrane yeast two-hybrid (MYTH) protein-protein interaction assay

The MYTH assay was performed as described previously (Grefen et al. 2009). To minimize potential background interactions mediated by yeast endogenous SEIPIN, the yeast *SEIPIN* gene (*FLD*) in the *Saccharomyces cerevisiae* THY.AP4 strain was replaced with the *URA3* gene by homologous recombination (Feng et al. 2024). Then, bait and prey plasmids were co-transformed into the yeast *seipin* knock-out strain (THY.AP4/ΔFLD) using the Frozen-EZ Yeast Transformation II kit (Zymo Research). Transformants were selected on synthetic complete medium lacking leucine, tryptophan, uracil, and methionine (SC_-LWUM_) and incubated at 30 °C for 2–3 d. Individual colonies were cultured overnight in 3 mL of SC_-LWUM_ liquid medium in a shaking incubator at 30 °C and 280 rpm. Cultures were adjusted to an OD_₆₀₀_ of 1.0 and diluted 10-fold, and 4 µL of each dilution was spotted onto medium plates lacking leucine, tryptophan, uracil, methionine, histidine, and adenine (SC_-LWUMHA_) to assess protein-protein interactions. Methionine was added at a concentration of 0, 0.5, 5, 50, or 500 µM to modulate the expression of the methionine-repressible Cub-fused bait proteins (Grefen et al. 2009). Plates were incubated at 30 °C for 2-5 d and imaged daily. The empty Nub vector (pNub×32) was used as a negative control, and wild-type Nub (NubWT), which spontaneously interacts with Cub, was used as a positive control.

### LD visualization and protein subcellular localization

To visualize LDs in *N. benthamiana* leaves and Arabidopsis seeds, LDs were stained with the neutral lipid-specific dyes boron dipyrromethene (BODIPY) 493/503 (2 μg/mL) (Invitrogen) or monodansylpentane (MDH; 400 µM) (Abcepta) prepared in 50 mM PIPES buffer (1,4-piperazinediethanesulfonic acid, pH 7.0), as indicated in the figure legends. For Arabidopsis seeds, the seed coats of developing seeds (12 dpp) and mature seeds were removed by gently rolling the embryos out of the seed coats between a coverslip and microscope slide. Following staining, plant tissues were washed twice with 50 mM PIPES buffer (pH 7.0) and once with deionized water before mounting on microscope slides. To isolate LDs from seeds, approximately 2 mg of Arabidopsis seeds were homogenized in sucrose/TrisHCl buffer (500 mM sucrose in 100 mM TrisHCl, pH 7.5), followed by floatation centrifugation as described previously (Cai et al. 2015). Isolated LDs were stained with 0.4 µg/mL BODIPY 493/503 (Invitrogen) in 50 mM PIPES buffer and visualized by confocal microscopy. Confocal images were acquired using a Zeiss confocal laser-scanning microscope equipped with an Airyscan detector. BODIPY 493/503 was excited with a 488-nm laser, and emission was collected from 500 to 540 nm. MDH was excited with a 405-nm laser, and emission was collected from 450 to 490 nm. Chlorophyll fluorescence was collected from 640 to 720 nm. The number and size of LDs in *N. benthamiana* leaves were quantified from z-stack series obtained from three independent experiments using the ‘Analyze Particles’ function in ImageJ (FIJI) as described previously (Baviskar 2011).

For protein subcellular localization studies, fluorescent proteins were fused to the proteins of interest and co-expressed with organelle markers. The ER was visualized using CFP fused to an N-terminal Kar2 signal peptide and a C-terminal ER retrieval signal (HDEL), as described previously (Cai et al. 2015). The microtubule network was visualized using mCherry fused to the microtubule-binding domain of mouse MAP4 (Marc et al. 1998). CFP, GFP, and mCherry were excited with 405-nm, 488-nm, and 561-nm lasers, respectively, and emission was collected from 450 to 490 nm for CFP, 500 to 550 nm for GFP, and 590 to 640 nm for mCherry. Colocalization of fluorescent proteins was quantified using the Coloc2 plugin in ImageJ (FIJI), based on the pixel-wise overlap between the two fluorescence channels as determined by Manders’ overlap coefficients (Manders et al. 1993).

### LD mobilization, seed germination and post-germinative seedling growth analysis

Arabidopsis seeds were sterilized and sown on ½ MS medium plates without sucrose or supplemented with 1% sucrose, as indicated in the figure legends. Seeds were stratified for 3 d in the dark at 4 °C and then transferred to an environmental chamber maintained at 22 °C to initiate germination in the dark. The number of germinated seeds was recorded, and hypocotyl lengths were measured at 3 and 4 d after the initiation of germination. LDs in seedlings at 1, 2, and 4 d after the initiation of germination were stained with BODIPY 493/503 and imaged using confocal microscopy.

### Seed oil content analysis

Seed oil content was analyzed as described previously with minor modifications (Cai et al. 2022). Briefly, 100 Arabidopsis seeds harvested from each plant were weighed, and fatty acid methyl esters (FAMEs) were prepared by transmethylation. Seed samples were treated with 1 mL of 12% boron trichloride in methanol (Sigma-Aldrich) containing heptadecanoic acid (17:0) as an internal standard and incubated at 85°C for 90 min. FAMEs were extracted by adding 1 mL of hexane and 2 mL of 1 M KCl, followed by centrifugation at 1,500 × g for 5 min. The hexane phase containing FAMEs was collected, dried and resuspended in 100 µL of hexane for Gas chromatography-mass spectrometry (GC-MS) analysis. FAMEs were analyzed using an Agilent 7890A gas chromatograph coupled to a 5975C mass selective detector (MSD) equipped with a SUPELCOWAX 10 capillary column (30 m × 0.25 mm i.d., 0.25 µm film thickness; Sigma-Aldrich). The oven temperature was initially set to 100°C and increased to 240°C at a rate of 15°C/min, followed by a 3-min hold at 240°C.

### Statistical analysis

Statistical analyses in this study were performed using GraphPad Prism (v11.1.0) (www.graphpad.com). Significant differences were determined by analysis of variance (ANOVA) followed by Tukey’s or Šídák’s multiple-comparisons test, as indicated in the figure legends. For BiFC assays and LD analysis, nine z-stack series from three independent infiltrations were used for quantification of each sample. For seed weight analysis, seeds harvested from four independent plants were used for measurements. Seed oil content was quantified from three independent batches of seeds harvested from different plants. Hypocotyl lengths were measured in more than 30 seedlings per line.

### Accession numbers

Arabidopsis gene accession numbers from The Arabidopsis Information Resource (TAIR) are as follows: DRP1A (At5g42080), DRP1B (At3g61760), DRP1C (At1g14830), DRP1D (At2g44590), DRP1E (At3g60190), DRP2A (At1g10290), DRP2B (At1g59610), SEIPIN1 (At5g16460), LDIP (At5g16550). The GenBank accession number of *Mus musculus* DGAT2 is BC043447. The accession numbers of *N. benthamiana* genes from Sol Genomics Network (SGN) draft genome v0.4.4 are as follows: DRP1 (NbS00015663g0006.1; NbS00021492g0001.1; NbS00033686g0006.1; NbS00054358g0003.1), DRP2 (NbS00031648g0011.1).

### Supplementary Data

The following materials are available in the online version of this article.

**Supplementary Figure S1.** Full length protein sequences of *N. benthamiana* DRP1 (A) and DRP2 (B) co-immunoprecipitated with Arabidopsis SEIPIN1 and LDIP.

**Supplementary Figure S2**. Deduced polypeptide sequence alignment of DRP homologs used to generate the phylogenetic tree in Figure 1.

**Supplementary Figure S3.** Lipid droplets (LDs) in mature seeds of Arabidopsis *drp1e*, *drp2a*, and *drp2b* loss-of-function mutants.

**Supplementary Figure S4.** Genotyping of Arabidopsis *drp1a-2*, *drp1a_salk*, and *drp1a_rsw9* mutants.

**Supplementary Figure S5.** Quantification of colocalization between GFP-tagged DRP1A or DRP1A^K47E^ and mCherry-tagged MAP4, SEIPIN1, or LDIP.

**Supplementary Figure S6.** Quantification of colocalization between SEIPIN1-DRP1A or LDIP-DRP1A BiFC signals and fluorescent markers of microtubules (mCherry-MAP4), the ER (CFP-HDEL), or LDs (stained with MDH).

**Supplementary Figure S7.** Interaction of DRP1A with SEIPIN1 and LDIP in the split-ubiquitin yeast two-hybrid (Y2H) assay.

**Supplementary Figure S8.** Influence of DRP1A on the mouse DGAT2 (MmDGAT2)-induced LD phenotype in *N. benthamiana* leaves.

**Supplementary Figure S9.** Seed germination analysis of Arabidopsis *drp1a* mutants.

**Supplementary Figure S10.** Effects of *SEIPIN* disruption on LD mobilization.

**Supplementary Table S1.** Names and sequences of primers used in this study.

**Supplementary Data Set S1.** List of *N. benthamiana* proteins that co-immunoprecipitated with GFP-fused Arabidopsis LDIP and SEIPIN1 with or without co-expressed Arabidopsis LEC2 (Reproduced from Pyc et al., 2021).

## Acknowledgments

We thank Dr. Antje Heese (University of Missouri-Columbia) for providing seeds of the *drp1a_salk* and *drp1a_2* mutant lines and for advice on genotyping these mutants, Dr. Richard Cyr (Pennsylvania State University) for providing the binary plasmid containing mouse MAP4, and Douglas Whitten (Michigan State University Proteomics Core Facility) for assistance with proteomic analysis.

## Author contributions

YC, JD, RTM, and KDC conceptualized the study based on a previous screening for protein interactors of lipid droplet proteins. YC, NE, YW, SKG, and DS performed the experiments. YC, SYB, JD, RTM, and KDC contributed to experimental design and interpretation of the results. YC and KDC prepared the first draft of the manuscript, with contributions from SYB, JD, and RTM. All authors reviewed and approved the final version of the manuscript.

## Data availability

All the data acquired from this study are included in the main text and Supplementary information. Proteomics data has also been deposited at the ProteomeXChange Consortium via the PRIDE partner repository (Accession number identifier PXD023043).

## SUPPLEMENTARY FIGURE LEGENDS

**Supplementary Figure S1.** Full length protein sequences of *N. benthamiana* DRP1 (A) and DRP2 (B) co-immunoprecipitated with Arabidopsis SEIPIN1 and LDIP. DRP peptide fragments detected in the SEIPIN1, LDIP+LEC2, or both pull-downs are highlighted in red, yellow, and blue, respectively.

**Supplementary Figure S2**. Deduced polypeptide sequence alignment of DRP homologs used to generate the phylogenetic tree in Figure 1. Consensus amino acids are highlighted in yellow.

Representative confocal microscopy images of LDs in mature seeds of *drp1e*, *drp2a*, *drp2b*, and wild-type (WT) lines. LDs were stained with BODIPY and shown in green. Scale bar = 4 µm.

Confirmation of single T-DNA insertions in Arabidopsis *drp1a-2* and *drp1a_salk* mutants (A) and the single nucleotide mutation in *drp1a_rsw9* mutant (B), compared with their respective wild-type plants. Sequences of primers used for genotyping, including T-DNA border and gene-specific primers are listed in Supplementary Table S1. **Supplementary Figure S5.** Quantification of colocalization between GFP-tagged DRP1A or DRP1A^K47E^ and mCherry-tagged MAP4, SEIPIN1, or LDIP. Colocalization was quantified for the treatment groups shown in Figure 3 using Manders’ overlap coefficients, which measure the fraction of fluorescence in one channel that overlaps with the other channel. Data were obtained from three confocal microscopy images per treatment and are presented as mean ± SD (n = 3).

**Supplementary Figure S6.** Quantification of colocalization between SEIPIN1-DRP1A or LDIP-DRP1A BiFC signals and fluorescent markers of microtubules (mCherry-MAP4), the ER (CFP-HDEL), or LDs (stained with MDH). Colocalization was quantified for the treatment groups shown in Figures 4C and 5C using Manders’ overlap coefficients, which measure the fraction of fluorescence in one channel that overlaps with the other channel. Data were obtained from three confocal microscopy images per treatment and are presented as mean ± SD (n = 3).

Yeast cells were co-transformed with pairs of N-terminal ubiquitin (Nub)-fused DRP1A or DRP1A^K47E^ and C-terminal ubiquitin (Cub)-fused SEIPIN1 or LDIP. The empty Nub vector (pNub×32) was used as a negative control, whereas wild-type Nub (NubWT), which spontaneously interacts with Cub, was used as a positive control. Cells of original concentration and 10× dilution were spotted onto plates containing complete supplement mixture lacking leucine, tryptophan, uracil, and methionine (SD_-LWUM_) to select for cells harboring both Nub and Cub vectors, or additionally lacking histidine and adenine (SD_-LWUMHA_) to detect interactions between Nub- and Cub-fused proteins. The indicated concentrations of methionine were added to tune the expression levels of Cub-fused proteins.

(A) Representative confocal microscopy images of *N. benthamiana* leaves expressing MmDGAT2 alone or co-expressing MmDGAT2 with Arabidopsis DRP1A or DRP1A^K47E^. LDs (green) were visualized by staining with BODIPY. Red color indicates chloroplast autofluorescence. The viral protein P19 was included in all samples to suppress transgene silencing. Leaf samples were imaged 5 d post infiltration. Images are z-stack projections. Scale bar = 20 µm. EV, empty vector.

(B, C) Quantification of LD numbers (B) and LD size (C) in infiltrated leaves shown in (A). LD size was measured as the area of BODIPY-stained fluorescent puncta. Values shown in violin plots were obtained from more than 80 LDs across nine z-stacks from three independent infiltrations for each treatment. LD number was quantified from nine z-stacks from three independent infiltrations for each treatment, and the data are presented as mean number of LDs per view ±SD (n = 9). Different letters indicate significant differences among treatments at *P* < 0.05 as determined by one-way ANOVA and Tukey’s multiple comparisons test.

**Supplementary Figure S9.** Seed germination analysis of Arabidopsis *drp1a* mutants.

Seeds were germinated on ½ MS medium without sucrose (A) or supplemented with 1% sucrose (B). Data are presented as means ± SD from three independent batches of seeds harvested from different plants. No significant difference between WT and mutant lines were detected by one-way ANOVA and Šídák’s multiple comparisons test.

**Supplementary Figure S10.** Effects of *SEIPIN* disruption on LD mobilization. Representative confocal microscopy images of LDs in wild-type and *seipin* mutant seedlings at 1, 2, and 4 days after the initiation of germination. LDs were visualized by BODIPY staining and are shown as green. Scale bar = 10 µm.

**Supplementary Table S1.** Names and sequences of primers used in this study.

**Supplementary Data Set S1.** List of *N. benthamiana* proteins that co-immunoprecipitated with GFP-fused Arabidopsis LDIP and SEIPIN1 with or without co-expressed Arabidopsis LEC2 (Reproduced from Pyc et al., 2021). Shown is the list of proteins that are detected in the GFP-LDIP and/or GFP-SEIPIN1 pull-down samples and are not present in the free GFP samples. Proteins detected in free GFP samples are considered as contamination and therefore are subtracted from the pull-down list. The complete proteomics dataset used to generate this list are deposited in the proteomics database PRIDE under accession number PXD023043. The accession numbers and detailed descriptions of *N. benthamiana* proteins were acquired from the *N. benthamiana* genome database v0.4.4 downloaded from Sol Genomics Network (www.solgenomics.net). Normalized spectral counts represent relative quantities of co-immunoprecipitated proteins.

