## Supplementary Data for "DYNAMIN-RELATED PROTEIN 1A Interacts with SEIPIN and LDIP to Modulate Lipid Droplet Biogenesis"

### Supplementary Figure S1

**A**

```
NbS00015663g0006.1      ---MENLIQLVNRLQRACTALGDHGEESALPTLWDALPSI--------------------
NbS00021492g0001.1      ---MENLIQLVNRLQRACTALGDHGEESALPTLWDALPSIAVVGGQVLRSPYSFDSDQWF
NbS00033686g0006.1      MTTMKSLIGLVNRIQMACTALGDYGGGDN-------------------------------
NbS00054358g0003.1      ---MESLIGLVNRIQRACTALGDYGGGDN-------------------------------
                           *:.** ****:* *******:*  .

NbS00015663g0006.1      ----------------------AVVGGQSSGKSSVLESIVGKDFLPRGSGIVTRRPLVLQ
NbS00021492g0001.1      RSICEFLKESVVASVWDALPSIAVVGGQSSGKSSVLESIVGKDFLPRGSGIVTRRPLVLQ
NbS00033686g0006.1      ----------SFSSLWDELPSVAVVGGQSSGKSSVLESIVGRDFLPRGSGIVTRRPLVLQ
NbS00054358g0003.1      ----------AFSSLWDALPSVAVVGGQSSGKSSVLESIVARDFLPRGSGIVTRRPLVLQ
                                              ******************.:******************

NbS00015663g0006.1      LHRLDEG-REYAEFGHLPRKRFTDFAAVRKEIADETDRETGRSKQISSVPIYLSIYSPNV
NbS00021492g0001.1      LHRLDEG-REYAEFGHLPRKRFTDFAAVRKEIADETDRETGRSKQISSVPIYLSIYSPNV
NbS00033686g0006.1      LHKTEKGQQEYAEFGHLPRRRFTDFTLVRREIQDETDRVTGKTKQISPVPIHLSIYSPNV
NbS00054358g0003.1      LHKTDDGQQEYAEFGHLPRRRFTDFAVVRKEISDETDRITGKTKQISPVPIHLSIYSPNV
                        **: :.* :**********:*****: **:** ***** **::**** ***:********

NbS00015663g0006.1      VNLTLIDLPGLTKVAVEGQSESIVADIENMVRSYIEKPNCIILAVSPANQDLATSDAIKI
NbS00021492g0001.1      VNLTLIDLPGLTKVAVEGQSESIVADIENMVRSYIEKPNCIILAVSPANQDLATSDAIKI
NbS00033686g0006.1      VNLTLIDLPGLTKVAVEEQPESVVKDIEDMVQSYVAKPNCIILAISPANQDIATSDAIKL
NbS00054358g0003.1      VNLTLIDLPGLTKVAVDGQSETIVEDIENMVRTYVEKPNCIILAVSPANQDIATSDAMKL
                        ****************: * *::* ***:**::*: ********:******:*****:*:

NbS00015663g0006.1      SREVDPKGERTFGVLTKIDLMDKGTDAVDILEGRAYKLQFPWIGVVNRSQQDINKNVDMI
NbS00021492g0001.1      SREVDPKGERTFGVLTKIDLMDKGTDAVDILEGRAYKLQFPWIGVVNRSQQDINKNVDMI
NbS00033686g0006.1      SREVDPTGERTFGVLTKLDLMDKGTNALDVLEGRAYRLQHPWVGIVNRSQADINKNVDMI
NbS00054358g0003.1      AREVDPTGERTFGVLTKLDLMDKGTNALDVLEGRAYRLQHPWVGIVNRSQADINKNVDMI
                        :*****.**********:*******:*:*:******:**.**:*:***** *********

NbS00015663g0006.1      AARRREKEYFSSTPEYRHMANRMGSEHLGKVMSKHLESVIKSRIPGLQSLINKTIIELEN
NbS00021492g0001.1      AARRREKEYFSSTPEYRHMANRMGSEHLGKVMSKHLESVIKSRIPGLQSLINKTIIELEN
NbS00033686g0006.1      YARRKEREYFASSPDYGHLASKMGSEYLAKLLSKHLESVIRAKIPSITSVINKSIDELES
NbS00054358g0003.1      YARRKEREYFATSPDYGHLASKMGSEYLAKLLSKHLEQFIKARIPSITSLINKSIDELES
                         ***:*:***:::*:* *:*.:****:*.*::*****..*:::**.: *:***:* ***.

NbS00015663g0006.1      ELSRLGKPIATDAGGKLYMIMEVCRTFDGIFKEHLDGVRPGGDKIYYVFDNQLPAALKRL
NbS00021492g0001.1      ELSRLGKPIATDAGNVCLLSCGYTMYVMSWL---------LECMFAFLWLYNLPAALKRL
NbS00033686g0006.1      EMDHLGRPIAVDTGAQLYTILELCRAFDKIFKEHLDGGRPGGDRIYGVFDNQLPAALRKL
NbS00054358g0003.1      EMDHLGRPIAVDSGAQLYTILELCRAFDKIFKEHLDGGRPGGDRIYGVFDNQLPAALRKL
                        *:.:**:***.*:*            .   :             :  ::  :*****::*

NbS00015663g0006.1      QFDKQLSMDNVRKLITEADGYQPHLIAPEQGYRRLIESSLTSMKGPAEAAVDAVHAILKE
NbS00021492g0001.1      QFDKQLSMDNVRKLITEADGYQPHLIAPEQGYRRLIESSLTSMKGPAEAAVDAVHAILKE
NbS00033686g0006.1      PFDRHLSIQNVRKVVSEADGYQPHLIAPEQGYRRLIEGALNYFRGPAEASVDAVHFVLKE
NbS00054358g0003.1      PFDRYLSVQNVRKVVSEADGYQPHLIAPEQAGLNST------FSTSA----LTTPFSLIL
                         **: **::****:::**************.  .        :   *     :.   *  

NbS00015663g0006.1      LVHKSIS---ETA--------VNGAAVESLERMRDESKKATLQLVEMECSYLTVDFFRKL
NbS00021492g0001.1      LVHKSIS---ETAQYPSLRVEVNGAAVESLERMRDESKKATLQLVEMECSYLTVDFFRKL
NbS00033686g0006.1      LVRNSVAECQELKRFPSLQSAIAVASYEALEKFRDEGRKTVLRLVDMESSYLTVDFFRKL
NbS00054358g0003.1      -LFLNVLLEQELKRFPSLQSTIAAASNEALEKFRDEGKKTVVRLVDMESSYLTVDFFRKL
                         :  .:    *          :  *: *:**::***.:*:.::**:**.***********

NbS00015663g0006.1      PQDIEKGGNPTH---------SIFDRYNDSYLRRIGSNVLSYVNMVCATLRNSIPKSVVY
NbS00021492g0001.1      PQDIEKGGNPTH---------SIFDRYNDSYLRRIGSNVLSYVNMVCATLRNSIPKSVVY
NbS00033686g0006.1      PQEVEKGGNPATTKGGNPAATPAVDRYAEGHFRRIGSNVSSYVNMVTDTLRNTIPKAVVY
NbS00054358g0003.1      PQEMEN------QKGGKPEATAAVDRYGEYHFRRIGSNVSSYVNMVSDTLRNTIPKAVVY
                        **::*:                 .*** : ::******* ******  ****:***:***

NbS00015663g0006.1      CQVREAKRSLLDHFFTDLGKKEGKQLGTLLDEDPAIMQRRISLAKRLELYRAAQGEIDSV
NbS00021492g0001.1      CQVREAKRSLLDHFFTDLGKKEGKQLGTLLDEDPAIMQRRISLAKRLELYRAAQGEIDSV
NbS00033686g0006.1      CQVKEAKQSLLNHFYIQIGKEEGKALAELLDEDPALMEKRVQCAKRLELYKKARDEIESV
NbS00054358g0003.1      CQVKEAKQSLLNYFYTQIGKKEVL------------------------------------
                        ***:***:***::*: ::**:*

NbS00015663g0006.1      AWAK
NbS00021492g0001.1      AWAK
NbS00033686g0006.1      SWVQ
NbS00054358g0003.1      ----
```

Continued the next page

### Supplementary Figure S1

## B

```
>NbS00031648g0011.1

MEAIEELTQLSDSMKQAAALLADEDVDETSSKRSSTFLNVVAIGGTGAGKSAVLNSLVGHPALPTGEGGATRAPICIDLKRDSSLS
TKSIVLQIDSKSQPVSASALRHSLQDRLSKISSKSRDEIYLKLRTSTAPPLKLIDLPGVDKGNLDDSLTEYVEHNDAILLIVISAA
QAPEVASCKAIRIAKEYDSECTRTVGVISKIDQAASEPKVLAAVQALLSGQGPRSTADIPWVALIGQSVSIASAQSGSVGSDNSLE
TAWRAESESLKSILTGAPQGKLGRLALVETLAHQIRSRMKVRLPNLLSGLQGKSQVVQDELVRLGEQMVNSAEGTKALALELCREF
EDKFLLHITGGEGEGWKVVTSFEGNFPNRIKQLPLDRHFDINNVKRIVLEADGYQPYLISPEKGLRSLIKGVLELAKEPSRLCVDE
VHRVLVDLVSSAANATPGLGRYPPFKREVVAIASAALDGFKTDAKKMVVALVDMERVFVPPQHFIRLVQRRMDRQRREDELKNRGS
KKAHESEQSILNRATSPQTGAQQGGGSLKSTKEKPSQQDKDASEGSALKTAGPEGEITAGFLLKRSAKTNGWSKRWFVLNEKTGKL
GYTKKQEERHFRGVITLEECNLEEVPDEEEAPAPAKSSKDKKANGPDVAKAPNLVFKITSRVPYKTVLKAHSAVILKAESVADKME
WLSKLRTVISSKGGQVKGESGPPIRHSLSDGSLETMTRRPVDPEEELRWMAQEVRGYVEAVLNSLAANVPKAVVLCQVEKAKEDML
TKLYSSISAQSTAKIEELLQEDQNVKRRRERIQKQSSLLSKLTRQLSIHDNRAAAAASYTNGEAESSPTASGPSSGDDWRSAFDAA
ANGPSSLSRYGSGGSSRRYSEATENGNANTRSSSAGRRTPNRLPPGPPQSGSGYRS
```

**Supplementary Figure S1.** Full length protein sequences of *N. benthamiana* DRP1 (A) and DRP2 (B) co-immunoprecipitated with Arabidopsis SEIPIN1 and LDIP. DRP peptide fragments detected in the SEIPIN1, LDIP+LEC2, or both pull-downs are highlighted in red, yellow, and blue, respectively.

### Supplementary Figure S2

```
Consensus           XXXMEXLIXLVNXIQRACTXLGDXGX---XXXXXSL------------------------------------------WXXLPXVAVVGGQSSGKSSVLESIVGXDFLPR
NbS00033686g0006.1  MTTMKSLIGLVNRIQMACTALGDYGG--GDNSFSSL------------------------------------------WDELPSVAVVGGQSSGKSSVLESIVGRDFLPR  66
NbS00015663g0006.1  ---MENLIQLVNRLQRACTALGDHGE---ESALPTL------------------------------------------WDALPSIAVVGGQSSGKSSVLESIVGKDFLPR  62
NbS00054358g0003.1  ---MESLIGLVNRIQRACTALGDYGG--GDNAFSSL------------------------------------------WDALPSVAVVGGQSSGKSSVLESIVARDFLPR  63
NbS00021492g0001.1  ---MENLIQLVNRLQRACTALGDHGE---ESALPTLWDALPSIAVVGGQVLRSPYSFDSDQWFRSICEFLKESVVASVWDALPSIAVVGGQSSGKSSVLESIVGKDFLPR  104
NbS00031648g0011.1  MEAIEELTQLSDSMKQAAALLADEDV---DET-SSK---------------------------R--------------SSTFLNVVAIGGTGAGKSAVLNSLVGHPALPT  65
AtDRP1A             ---MENLISLVNKIQRACTALGDHGD---SSALPTL------------------------------------------WDSLPAIAVVGGQSSGKSSVLESIVGKDFLPR  62
AtDRP1B             ---MESLIALVNKIQRACTALGDHGE---GSSLPTL------------------------------------------WDSLPAIAVVGGQSSGKSSVLESVVGKDFLPR  62
AtDRP1C             MATMKSLIGLINKIQRACTVLGDHGG-EG----MSL------------------------------------------WEALPTVAVVGGQSSGKSSVLESVVGRDFLPR  63
AtDRP1D             ---MESLIVLINTIQRACTVVGDHGG--DSNALSSL------------------------------------------WEALPSVAVVGGQSSGKSSVLESIVGRDFLPR  63
AtDRP1E             MTTMESLIGLVNRIQRACTVLGDYGGGTGSNAFNSL------------------------------------------WEALPTVAVVGGQSSGKSSVLESIVGRDFLPR  68
AtDRP2A             MEAIDELSQLSDSMKQAASLLADEDP---DETSSSK---------------------------R--------------PATFLNVVALGNVGAGKSAVLNSLIGHPVLPT  66
AtDRP2B             MEAIDELSQLSDSMRQAASLLADEDP---DETSSSR---------------------------R--------------PATSLNVVALGNVGAGKSAVLNSLIGHPVLPT  66
```

```
Consensus           GSGIVTRRPLVLQLHXXDXGXXEYAEFLHLPXK-XFTDFAAVRXEIXDETDR-XTGK-XKQISXVPIXLSIYSPNVVNLTLIDLPGLTKVAVDGQXEXIVXDIEXMVRSY
NbS00033686g0006.1  GSGIVTRRPLVLQLHKTEKGQQEYAEFGHLPRR-RFTDFTLVRREIQDETDR-VTGK-TKQISPVPIHLSIYSPNVVNLTLIDLPGLTKVAVEEQPESVVKDIEDMVQSY  173
NbS00015663g0006.1  GSGIVTRRPLVLQLHRLDEG-REYAEFGHLPRK-RFTDFAAVRKEIADETDR-ETGR-SKQISSVPIYLSIYSPNVVNLTLIDLPGLTKVAVEGQSESIVADIENMVRSY  168
NbS00054358g0003.1  GSGIVTRRPLVLQLHKTDDGQQEYAEFGHLPRR-RFTDFAVVRKEISDETDR-ITGK-TKQISPVPIHLSIYSPNVVNLTLIDLPGLTKVAVDGQSETIVEDIENMVRTY  170
NbS00021492g0001.1  GSGIVTRRPLVLQLHRLDEG-REYAEFGHLPRK-RFTDFAAVRKEIADETDR-ETGR-SKQISSVPIYLSIYSPNVVNLTLIDLPGLTKVAVEGQSESIVADIENMVRSY  210
NbS00031648g0011.1  GEGGATRAPICIDLKR-DSSLSTKSIVLQIDSKSQPVSASALRHSLQDRLSK-ISSK-SRD----EIYLKLRTSTAPPLKLIDLPGVDKGNLD----------DSLT-EY  157
AtDRP1A             GSGIVTRRPLVLQLQKIDDGTREYAEFLHLPRK-KFTDFAAVRKEIQDETDR-ETGR-SKAISSVPIHLSIYSPNVVNLTLIDLPGLTKVAVDGQSDSIVKDIENMVRSY  169
AtDRP1B             GAGIVTRRPLVLQLHRIDEG-KEYAEFMHLPKK-KFTDFAAVRQEISDETDR-ETGRSSKVISTVPIHLSIFSPNVVNLTLVDLPGLTKVAVDGQPESIVQDIENMVRSF  169
AtDRP1C             GSGIVTRRPLVLQLHKTEDGTTEYAEFLHAPKK-RFADFAAVRKEIEDETDR-ITGK-SKQISNIPIQLSIYSPNVVNLTLIDLPGLTKVAVDGQPESIVQDIENMVRSY  170
AtDRP1D             GSGIVTRRPLVLQLHKTENGTEDNAEFLHLTNK-KFTNFSLVRKEIEDETDR-ITGK-NKQISSIPIHLSIFSPNVVNLTLIDLPGLTKVAVEGQPETIVEDIESMVRSY  170
AtDRP1E             GSGIVTRRPLVLQLHKTDDGTEEYAEFLHLPKK-QFTDFALVRREIQDETDR-ITGK-NKQISPVPIHLSIYSPNVVNLTLIDLPGLTKVAVEGQPETIAEDIESMVRTY  175
AtDRP2A             GENGATRAPIIIELSR-ESSLSSKAIILQIDNKSQQVSASALRHSLQDRLSKGASGK-NRD----EINLKLRTSTAPPLKLVDLPGLDQRIVD----------ESMIAEY  160
AtDRP2B             GENGATRAPIIIDLSR-EESLSSKAIILQIDNKNQQVSASALRHSLQDRLSKGASGR-GRD----EIYLKLRTSTAPPLKLIDLPGLDQRIVD----------DSMIGEH  160
```

```
Consensus           XEKPNCIILAISPANQ--DIATSDAIKIAREVDPXGXRTFGVLTKIDLMDKGTXALDXL------EGRXYXLXXPWVGXVNRS------QAD-INKNVDMIXARRXEXEY
NbS00033686g0006.1  VAKPNCIILAISPANQ--DIATSDAIKLSREVDPTGERTFGVLTKLDLMDKGTNALDVL------EGRAYRLQHPWVGIVNRS------QAD-INKNVDMIYARRKEREY  268
NbS00015663g0006.1  IEKPNCIILAVSPANQ--DLATSDAIKISREVDPKGERTFGVLTKIDLMDKGTDAVDIL------EGRAYKLQFPWIGVVNRS------QQD-INKNVDMIAARRREKEY  263
NbS00054358g0003.1  VEKPNCIILAVSPANQ--DIATSDAMKLAREVDPTGERTFGVLTKLDLMDKGTNALDVL------EGRAYRLQHPWVGIVNRS------QAD-INKNVDMIYARRKEREY  265
NbS00021492g0001.1  IEKPNCIILAVSPANQ--DLATSDAIKISREVDPKGERTFGVLTKIDLMDKGTDAVDIL------EGRAYKLQFPWIGVVNRS------QQD-INKNVDMIAARRREKEY  305
NbS00031648g0011.1  VEHNDAILLIVISAAQAPEVASCKAIRIAKEYDSECTRTVGVISKIDQAASEPKVLAAVQALLSGQGPRSTADIPWVALIGQSVSIASAQSGSVGSDNSLETAWRAESES  267
AtDRP1A             IEKPNCIILAISPANQ--DLATSDAIKISREVDPSGDRTFGVLTKIDLMDKGTDAVEIL------EGRSFKLKYPWVGVVNRS------QAD-INKNVDMIAARKREREY  264
AtDRP1B             IEKPNCIILAISPANQ--DLATSDAIKISREVDPKGDRTFGVLTKIDLMDQGTNAVDIL------EGRGYKLRYPWVGVVNRS------QAD-INKSVDMIAARRRERDY  264
AtDRP1C             VEKPNCIILAISPANQ--DIATSDAIKLAREVDPTGERTFGVATKLDIMDKGTDCLDVL------EGRSYRLQHPWVGIVNRS------QAD-INKRVDMIAARRKEQEY  265
AtDRP1D             VEKPNCLILAISPANQ--DIATSDAMKLAKEVDPIGDRTFGVLTKLDLMDKGTNALDVI------NGRSYKLKYPWVGIVNRS------QAD-INKNVDMMVARRKEREY  265
AtDRP1E             VDKPNCIILAISPANQ--DIATSDAIKLAKDVDPTGERTFGVLTKLDLMDKGTNALEVL------EGRSYRLQHPWVGIVNRS------QAD-INKNVDMMLARRKEREY  270
AtDRP2A             AQHNDAILLVIVPASQASEISSSRALKIAKEYDPESTRTIGIIGKIDQAAENSKALAAVQALLSNQGPPKTTDIPWVAVIGQSVSIASAQSG--SGENSLETAWRAESES  268
AtDRP2B             AQHNDAILLVVVPASQASEISSSRALKIAKEYDPESTRTVGIISKIDQAAENPKSLAAVQALLSNQGPPKTTDIPWVALIGQSVSIASAQSG--GSENSLETAWRAESES  268
```

```
Consensus           FXX----XPXYXHLAXKMGSEXLXKXLSKHLESVIKXRIPXIXSLINKXIXELEXELXRLGXPIAXDAGX--------XLYX---ILEXCRAFDXXFKEHLDGGRXGGXX
NbS00033686g0006.1  FAS----SPDYGHLASKMGSEYLAKLLSKHLESVIRAKIPSITSVINKSIDELESEMDHLGRPIAVDTGA--------QLYT---ILELCRAFDKIFKEHLDGGRPGGDR  363
NbS00015663g0006.1  FSS----TPEYRHMANRMGSEHLGKVMSKHLESVIKSRIPGLQSLINKTIIELENELSRLGKPIATDAGG--------KLYM---IMEVCRTFDGIFKEHLDGVRPGGDK  358
NbS00054358g0003.1  FAT----SPDYGHLASKMGSEYLAKLLSKHLEQFIKARIPSITSLINKSIDELESEMDHLGRPIAVDSGA--------QLYT---ILELCRAFDKIFKEHLDGGRPGGDR  360
NbS00021492g0001.1  FSS----TPEYRHMANRMGSEHLGKVMSKHLESVIKSRIPGLQSLINKTIIELENELSRLGKPIATDAGNVCLLSCGYTMYVMSWLLECMFAFLWLY-------------  398
NbS00031648g0011.1  LKSILTGAPQ-----GKLGRLALVETLAHQIRSRMKVRLPNLLSGLQGKSQVVQDELVRLGEQMVNSAEGTKAL-----------ALELCREFEDKFLLHITGGEGEGWK  361
AtDRP1A             FSN----TTEYRHLANKMGSEHLAKMLSKHLERVIKSRIPGIQSLINKTVLELETELSRLGKPIAADAGG--------KLYS---IMEICRLFDQIFKEHLDGVRAGGEK  359
AtDRP1B             FQT----SPEYRHLTERMGSEYLGKMLSKHLEVVIKSRIPGLQSLITKTISELETELSRLGKPVAADAGG--------KLYM---IMEICRAFDQTFKEHLDGTRSGGEK  359
AtDRP1C             FET----SPEYGHLASRMGSEYLAKLLSQHLETVIRQKIPSIVALINKSIDEINAELDRIGRPIAVDSGA--------QLYT---ILELCRAFDRVFKEHLDGGRPGGDR  360
AtDRP1D             FET----SPDYGHLATRMGSEYLAKLLSKLLESVIRSRIPSILSLINNNIEELERELDQLGRPIAIDAGA--------QLYT---ILGMCRAFEKIFKEHLDGGRPGGAR  360
AtDRP1E             FDT----SPDYGHLASKMGSEYLAKLLSKHLESVIRTRIPSILSLINKSIEELERELDRMGRPVAVDAGA--------QLYT---ILEMCRAFDKIFKEHLDGGRPGGDR  365
AtDRP2A             LKSILTGAPQ-----SKLGRIALVDTLASQIRSRMKLRLPSVLSGLQGKSQIVQDELARLGEQLVNSAEGTRAI-----------ALELCREFEDKFLLHLAGGEGSGWK  362
AtDRP2B             LKSILTGAPQ-----SKLGRIALVDTLASQIRSRMKLRLPNILTGLQGKSQIVQDELARLGEQLVSSAEGTRAI-----------ALELCREFEDKFLLHLAGGEGSGWK  362
```

```
Consensus           IYXVFDXQLPAALKXLPFDRHLSXXNVXKXVXEADGYQPHLIAPEQGYRRLIEXXLXXXXGPAEAXVDAVHXXLKXLVXKSXXETXELKRXPXLXXEVXAAAXXXLXXFR
NbS00033686g0006.1  IYGVFDNQLPAALRKLPFDRHLSIQNVRKVVSEADGYQPHLIAPEQGYRRLIEGALNYFRGPAEASVDAVHFVLKELVRNSVAECQELKRFPSLQSAIAVASYEALEKFR  473
NbS00015663g0006.1  IYYVFDNQLPAALKRLQFDKQLSMDNVRKLITEADGYQPHLIAPEQGYRRLIESSLTSMKGPAEAAVDAVHAILKELVHKSISETA-----------VNGAAVESLERMR  457
NbS00054358g0003.1  IYGVFDNQLPAALRKLPFDRYLSVQNVRKVVSEADGYQPHLIAPEQ-------AGLN---STFSTSALTTPFSLILLFLNVLLE-QELKRFPSLQSTIAAASNEALEKFR  459
NbS00021492g0001.1  -------NLPAALKRLQFDKQLSMDNVRKLITEADGYQPHLIAPEQGYRRLIESSLTSMKGPAEAAVDAVHAILKELVHKSISETAQ---YPSLRVEVNGAAVESLERMR  498
NbS00031648g0011.1  VVTSFEGNFPNRIKQLPLDRHFDINNVKRIVLEADGYQPYLISPEKGLRSLIKGVLELAKEPSRLCVDEVHRVLVDLVSSAANATPGLGRYPPFKREVVAIASAALDGFK  471
AtDRP1A             VYNVFDNQLPAALKRLQFDKQLAMDNIRKLVTEADGYQPHLIAPEQGYRRLIESSIVSIRGPAEASVDTVHAILKDLVHKSVNETVELKQYPALRVEVTNAAIESLDKMR  469
AtDRP1B             INSVFDNQFPAAIKRLQFDKHLSMDNVRKLITEADGYQPHLIAPEQGYRRLIESCLVSIRGPAEAAVDAVHSILKDLIHKSMGETSELKQYPTLRVEVSGAAVDSLDRMR  469
AtDRP1C             IYGVFDHQLPAALKKLPFDRHLSTKNVQKVVSEADGYQPHLIAPEQGYRRLIDGSISYFKGPAEATVDAVHFVLKELVRKSISETEELKRFPTLASDIAAAANEALERFR  470
AtDRP1D             IYGIFDYNLPTAIKKLPFDRHLSLQSVKRIVSESDGYQPHLIAPELGYRRLIEGSLNHFRGPAEASVNAIHLILKELVRKAIAETEELKRFPSLQIELVAAANSSLDKFR  470
AtDRP1E             IYGVFDNQLPAALKKLPFDRHLSLQSVKKIVSEADGYQPHLIAPEQGYRRLIEGALGYFRGPAEASVDAVHYVLKELVRKSISETEELKRFPSLQVELAAAANSSLEKFR  475
AtDRP2A             VVASFEGNFPNRIKQLPLDRHFDLNNVKRVVLEADGYQPYLISPEKGLRSLIKIVLELAKDPARLCVDEVHRVLVDIVSASANATPGLGRYPPFKREVVAIASAALDGFK  472
AtDRP2B             VVASFEGNFPNRIKKLPLDRHFDLNNVKRIVLEADGYQPYLISPEKGLRSLIKTVLELAKDPARLCVDEVHRVLVDIVSASANATPGLGRYPPFKREVVAIASAALDGFK  472
```

Continued the next page

### Supplementary Figure S2

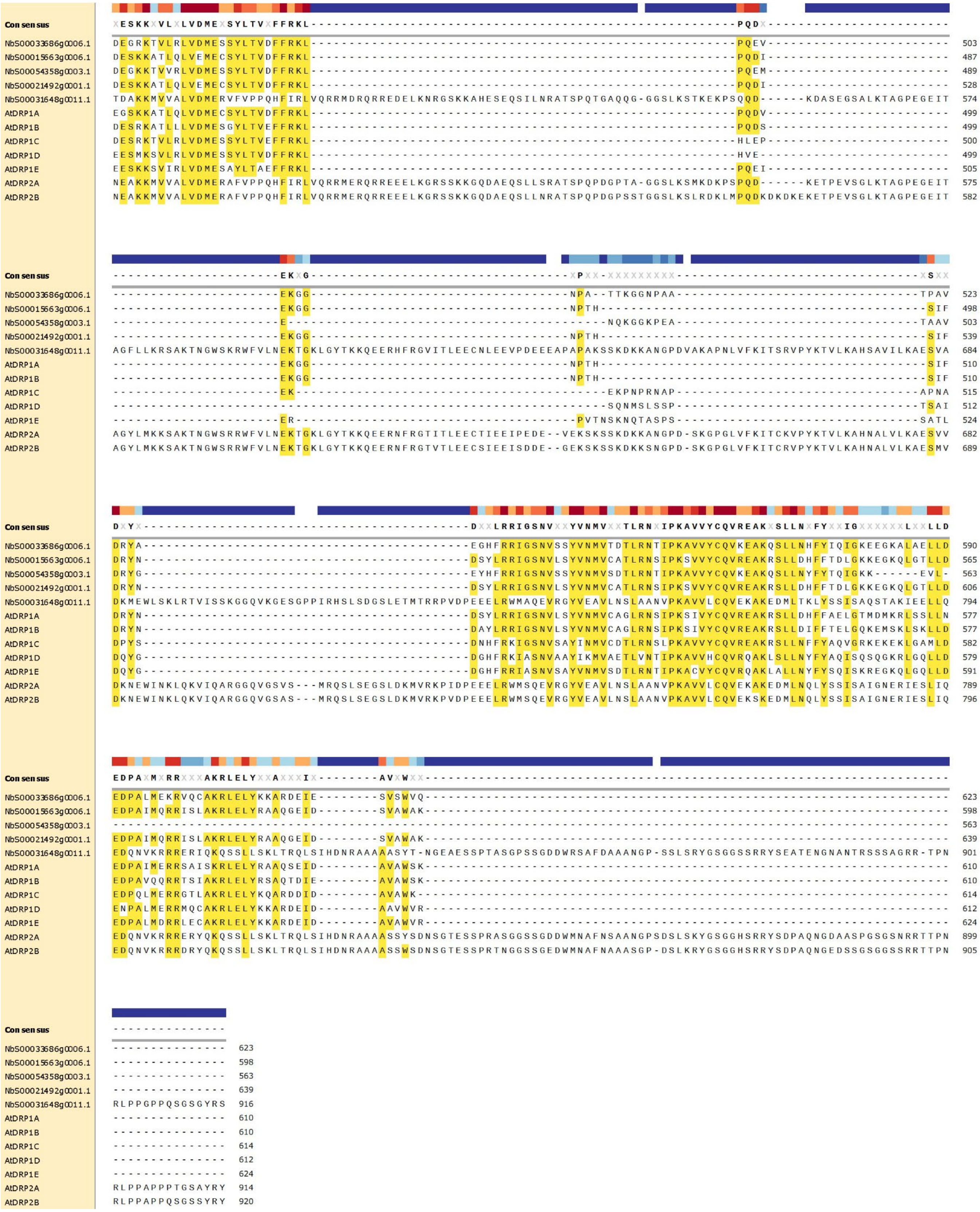



**Supplementary Figure S2.** Deduced polypeptide sequence alignment of DRP homologs used to generate the phylogenetic tree in Figure 1. Consensus amino acids are highlighted in yellow.

### Supplementary Figure S3

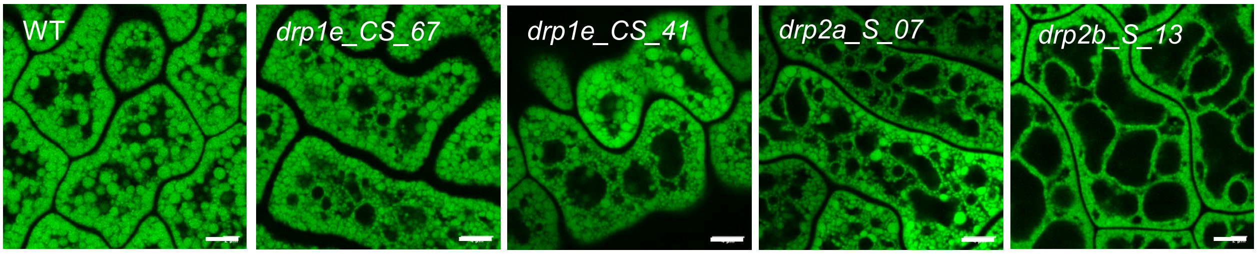


**Supplementary Figure S3.** Lipid droplets (LDs) in mature seeds of Arabidopsis *drp1e*, *drp2a*, and *drp2b* loss-of-function mutants.
Representative confocal microscopy images of LDs in mature seeds of *drp1e*, *drp2a*, *drp2b*, and wild-type (WT) lines. LDs were stained with BODIPY and shown in green. Scale bar = 4 µm.

### Supplementary Figure S4

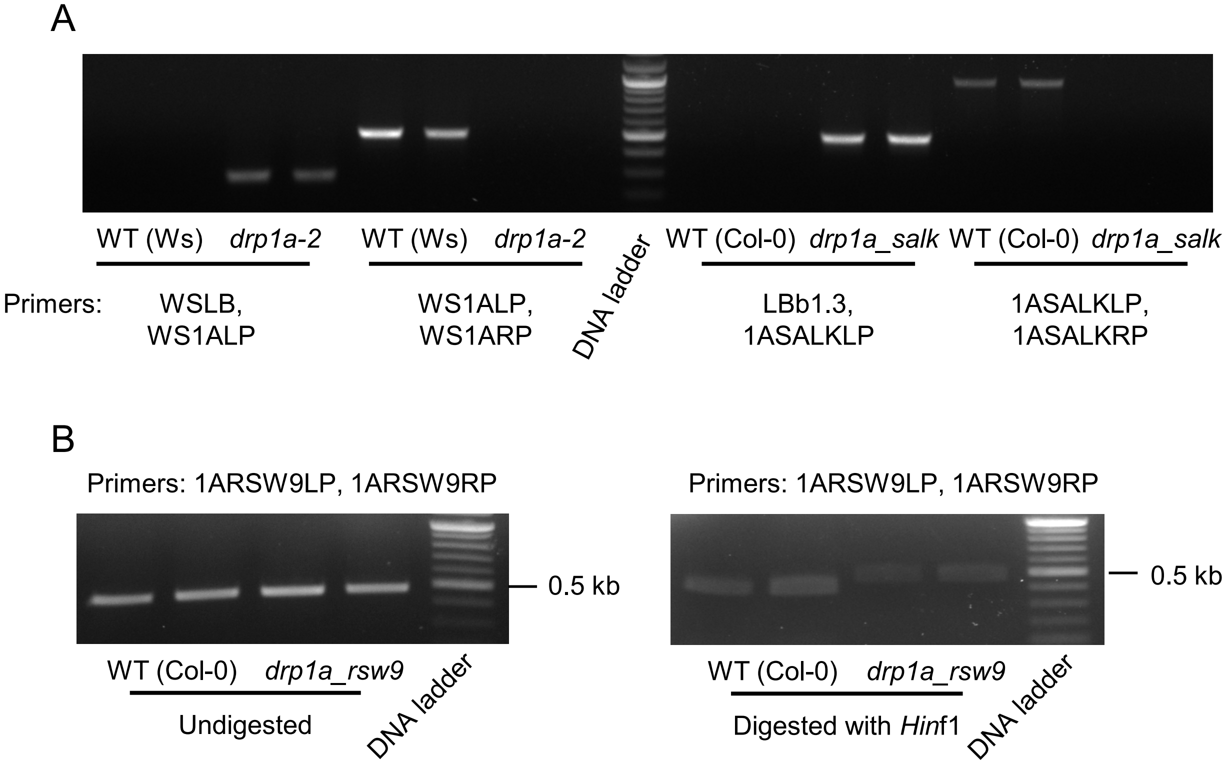


**Supplementary Figure S4.** Genotyping of Arabidopsis *drp1a-2*, *drp1a_salk*, and *drp1a_rsw9* mutants. Confirmation of single T-DNA insertions in Arabidopsis *drp1a-2* and *drp1a_salk* mutants (A) and the single nucleotide mutation in *drp1a_rsw9* mutant (B), compared with their respective wild-type plants. Sequences of primers used for genotyping, including T-DNA border and gene-specific primers are listed in Supplementary Table S1.

### Supplementary Figure S5

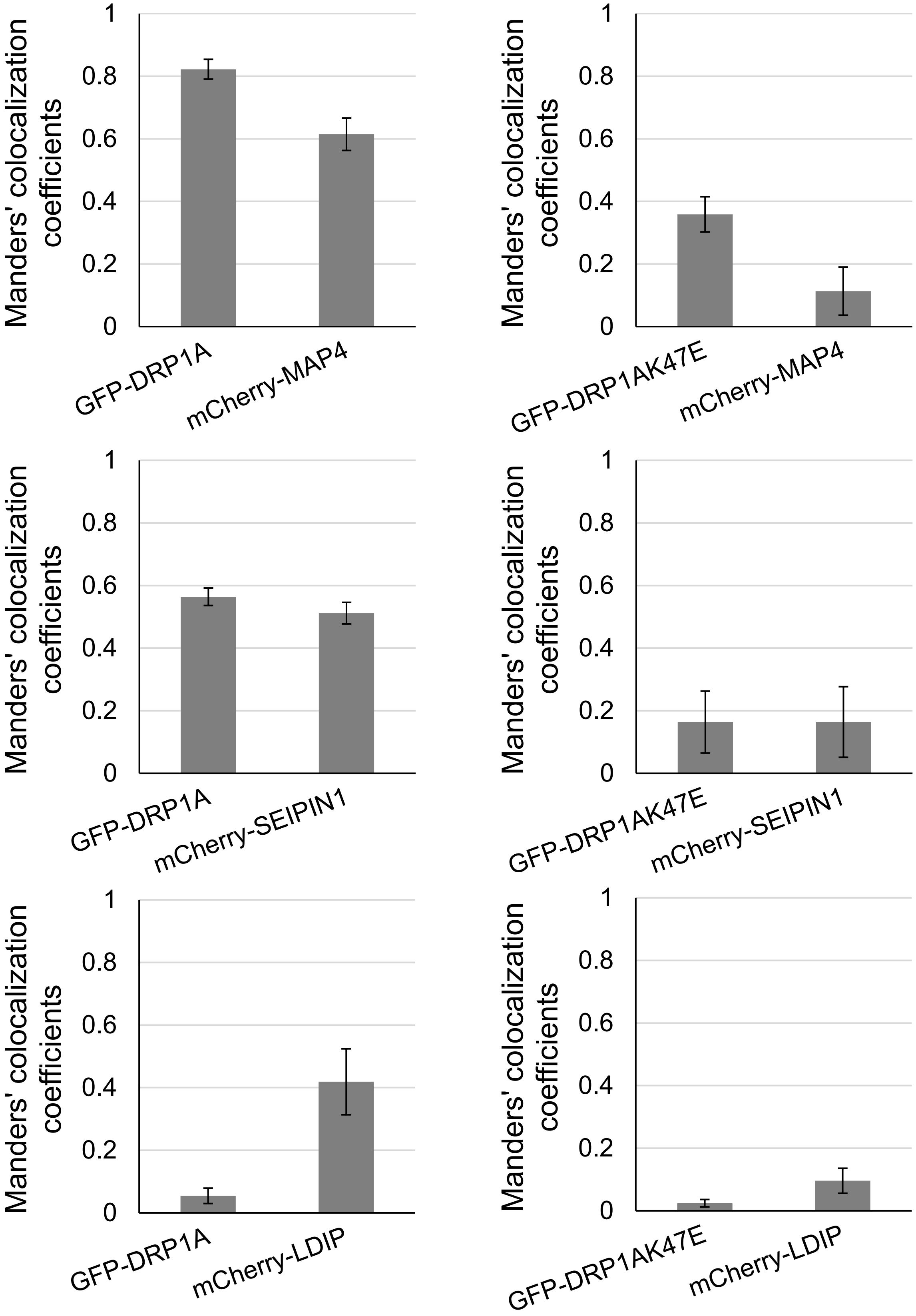


**Supplementary Figure S5.** Quantification of colocalization between GFP-tagged DRP1A or $DRP1A^{K47E}$ and mCherry-tagged MAP4, SEIPIN1, or LDIP. Colocalization was quantified for the treatment groups shown in Figure 3 using Manders’ overlap coefficients, which measure the fraction of fluorescence in one channel that overlaps with the other channel. Data were obtained from three confocal microscopy images per treatment and are presented as mean ± SD (n = 3).

### Supplementary Figure S6

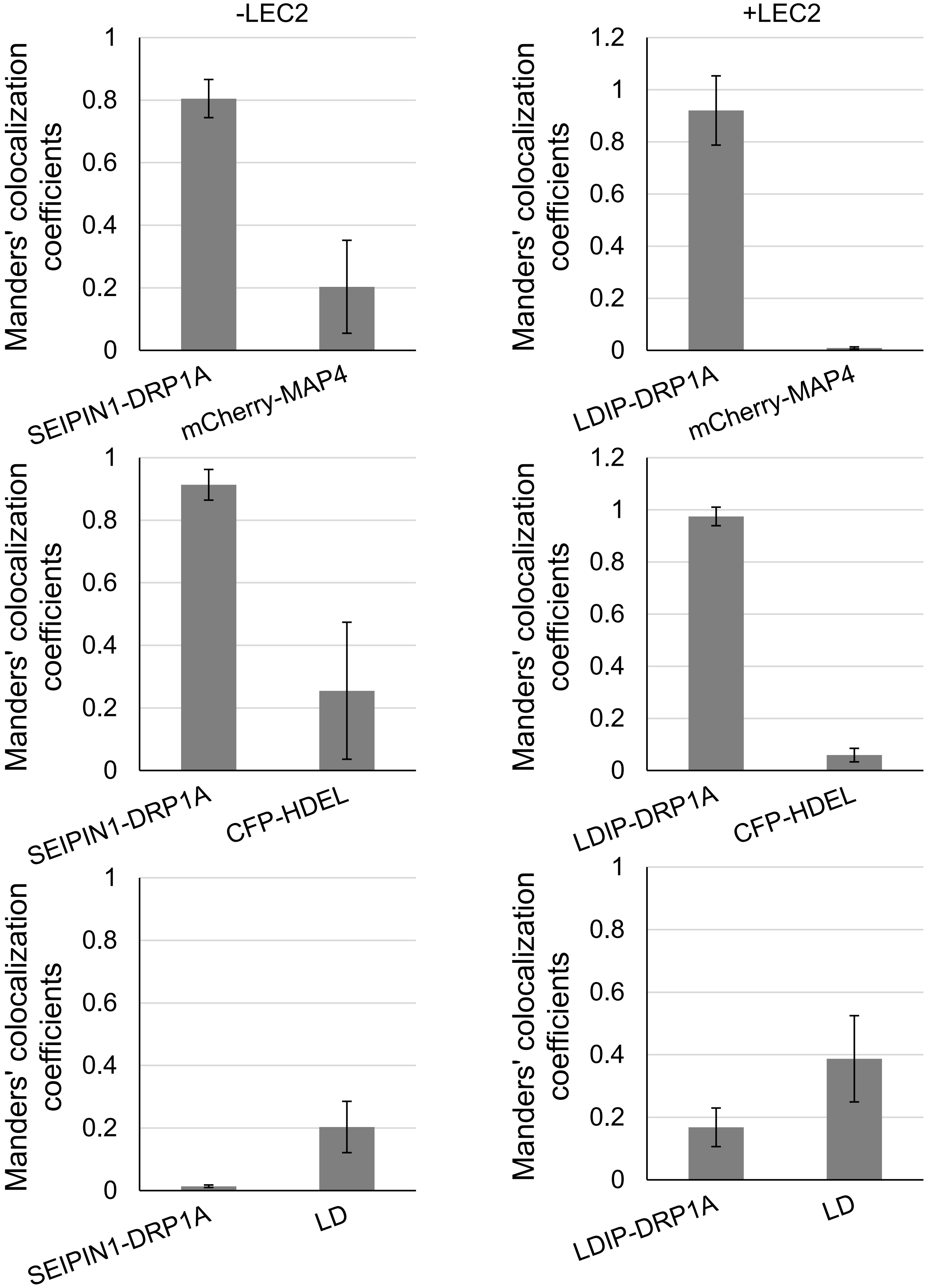


**Supplementary Figure S6.** Quantification of colocalization between SEIPIN1-DRP1A or LDIP-DRP1A BiFC signals and fluorescent markers of microtubules (mCherry-MAP4), the ER (CFP-HDEL), or LDs (stained with MDH). Colocalization was quantified for the treatment groups shown in Figures 4C and 5C using Manders’ overlap coefficients, which measure the fraction of fluorescence in one channel that overlaps with the other channel. Data were obtained from three confocal microscopy images per treatment and are presented as mean ± SD ($n = 3$).

### Supplementary Figure S7

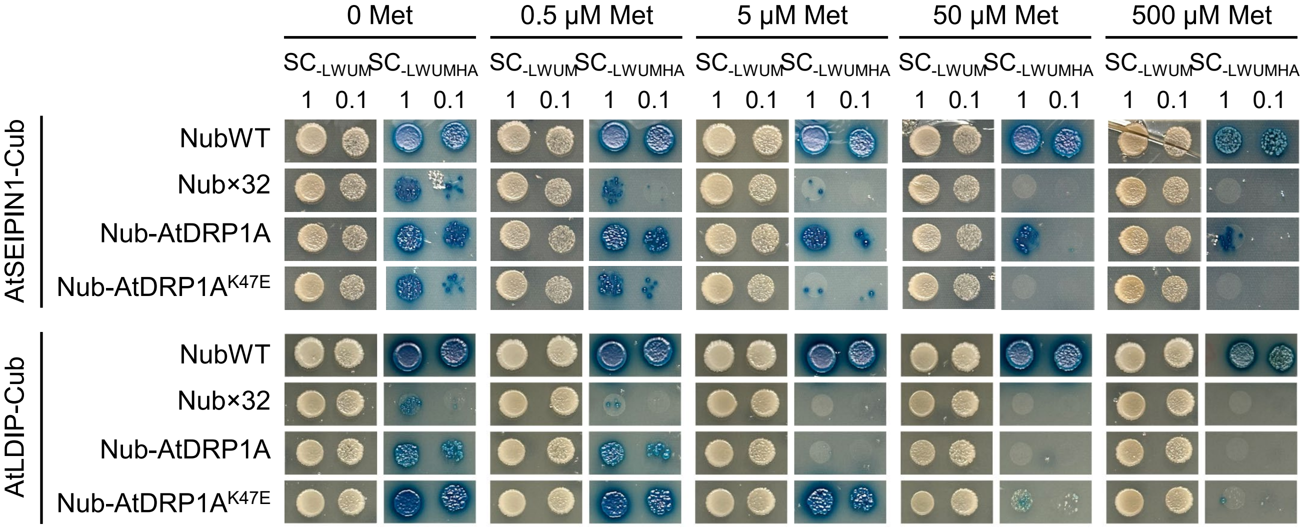



**Supplementary Figure S7.** Interaction of DRP1A with SEIPIN1 and LDIP in the split-ubiquitin yeast two-hybrid (Y2H) assay.

Yeast cells were co-transformed with pairs of N-terminal ubiquitin (Nub)-fused DRP1A or $DRP1A^{K47E}$ and C-terminal ubiquitin (Cub)-fused SEIPIN1 or LDIP. The empty Nub vector (pNub×32) was used as a negative control, whereas wild-type Nub (NubWT), which spontaneously interacts with Cub, was used as a positive control. Cells of original concentration and 10× dilution were spotted onto plates containing complete supplement mixture lacking leucine, tryptophan, uracil, and methionine ($SD_{-LWUM}$) to select for cells harboring both Nub and Cub vectors, or additionally lacking histidine and adenine ($SD_{-LWUMHA}$) to detect interactions between Nub- and Cub-fused proteins. The indicated concentrations of methionine were added to tune the expression levels of Cub-fused proteins.

### Supplementary Figure S8

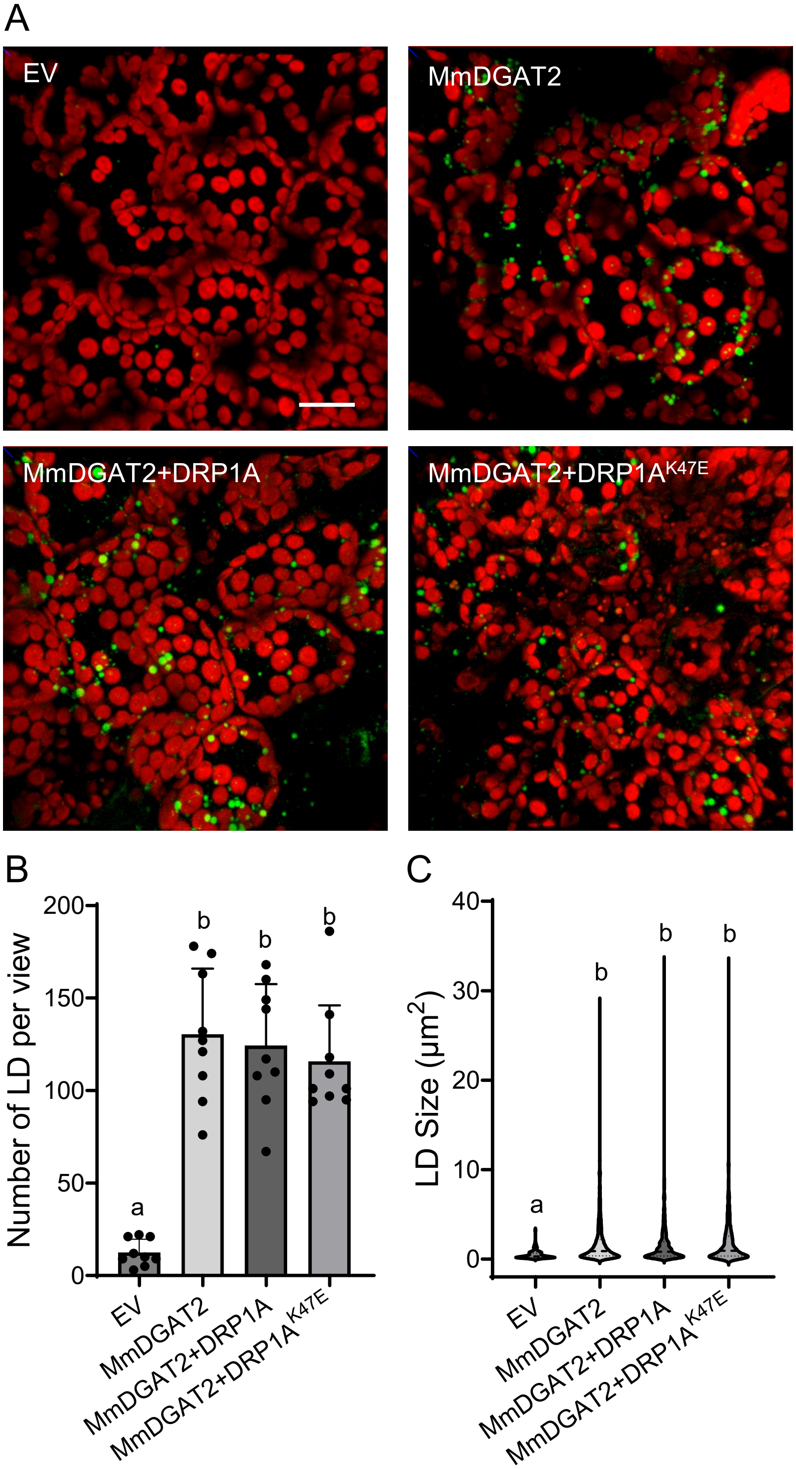


**Supplementary Figure S8.** Influence of DRP1A on the mouse DGAT2 (MmDGAT2)-induced LD phenotype in *N. benthamiana* leaves.

(A) Representative confocal microscopy images of *N. benthamiana* leaves expressing MmDGAT2 alone or co-expressing MmDGAT2 with Arabidopsis DRP1A or DRP1A$^{K47E}$. LDs (green) were visualized by staining with BODIPY. Red color indicates chloroplast autofluorescence. The viral protein P19 was included in all samples to suppress transgene silencing. Leaf samples were imaged 5 d post infiltration. Images are z-stack projections. Scale bar = 20 µm. EV, empty vector.

(B, C) Quantification of LD numbers (B) and LD size (C) in infiltrated leaves shown in (A). LD size was measured as the area of BODIPY-stained fluorescent puncta. Values shown in violin plots were obtained from more than 80 LDs across nine z-stacks from three independent infiltrations for each treatment. LD number was quantified from nine z-stacks from three independent infiltrations for each treatment, and the data are presented as mean number of LDs per view ±SD (n = 9). Different letters indicate significant differences among treatments at $P < 0.05$ as determined by one-way ANOVA and Tukey’s multiple comparisons test.

### Supplementary Figure S9

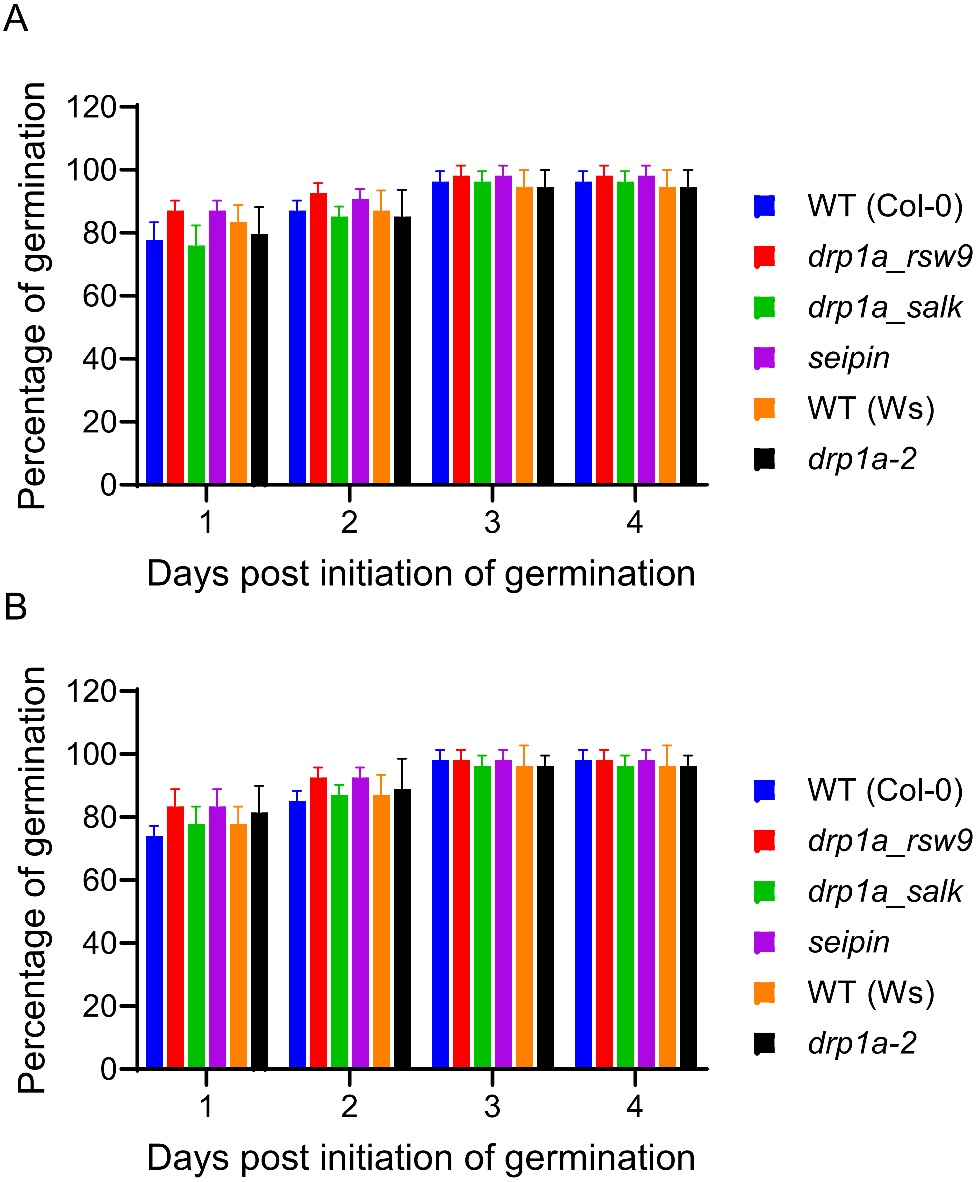


**Supplementary Figure S9.** Seed germination analysis of Arabidopsis *drp1a* mutants.
Seeds were germinated on ½ MS medium without sucrose (A) or supplemented with 1% sucrose (B). Data are presented as means ± SD from three independent batches of seeds harvested from different plants. No significant difference between WT and mutant lines were detected by one-way ANOVA and Šídák's multiple comparisons test.

### Supplementary Figure S10

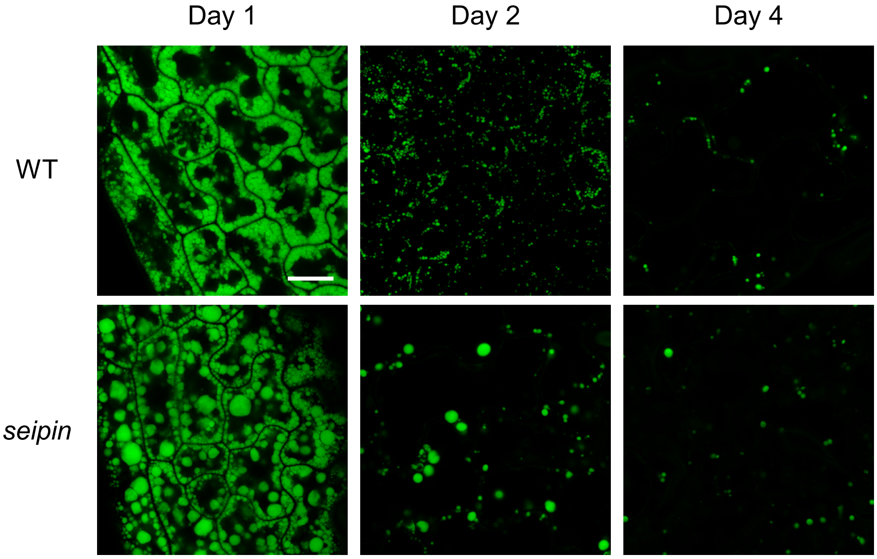


**Supplementary Figure S10.** Effects of *SEIPIN* disruption on LD mobilization.
Representative confocal microscopy images of LDs in wild-type and *seipin* mutant seedlings at 1, 2, and 4 days after the initiation of germination. LDs were visualized by BODIPY staining and are shown as green. Scale bar = 10 μm.

**Supplementary Table S1.** Names and sequences of primers used in this study.

| Primer Name | Sequence |
| --- | --- |
| WSLB | 5’- CATTTTATAATAACGCTGCGGACATATACA -3’ |
| WS1ALP | 5’- CAGCTACTGTATTTTGGGCTTCTCATTTG -3’ |
| WS1ARP | 5’- AAGTACAGAAACCCCTCTCCACAACAATC -3’ |
| LBb1 | 5’- GCGTGGACCGCTTGCTGCAACT -3’ |
| 1ASALKLP | 5’- CTTACTTCCACTGCATCCGTC -3’ |
| 1ASALKRP | 5’- AGAGTTTCTTCACCTCCCGA -3’ |
| 1ARSW9LP | 5’- ATCTTGCTACCTCAGATGCA -3’ |
| 1ARSW9RP | 5’- ATCTGCTTGGGAACGGTTGA -3’ |
| DRP1AB1L | 5’- GGGGACAAGTTTGTACAAAAAAGCAGGCTTAACCATGGAAAATCTGATCTCTCTGG -3’ |
| DRP1AB1R | 5’- GGGGACCACTTTGTACAAGAAAGCTGGGTCTCACTTGGACCAAGCAACAGCATC -3’ |
| S1B1L | 5’- GGGGACAAGTTTGTACAAAAAAGCAGGCTTAACCATGAGAATCCTCCAAAACAAAAC -3’ |
| S1B1R | 5’- GGGGACCACTTTGTACAAGAAAGCTGGGTCCTATGTATAACTTTTCTGTGTAGTAGC -3’ |
| LDIPB1L | 5’- GGGGACAAGTTTGTACAAAAAAGCAGGCTTAACCATGGCGCAAGATCACGACGAG -3’ |
| LDIPB2R | 5’- GGGGACCACTTTGTACAAGAAAGCTGGGTCTCAGTTGGTTGATTCGATGTTTAC -3’ |
| ADL1A3243F | 5’- GGGCCCGGCGCGCCAATGGAAAATCTGATCTCTCTGGTTAAC -3’ |
| ADL1A3243R13 | 5’- GGGCCCTTAATTAATCACTTGGACCAAGCAACAGCATC -3’ |
| pDONRSEI1F | 5’- GGGGACAAGTTTGTACAAAAAAGCAGGCTGGATGAGAATCCTCCAAAAC -3’ |
| pDONRSEI1R | 5’- GGGGACCACTTTGTACAAGAAAGCTGGGTGTGTATAACTTTTCTGTGTAGTAGC -3’ |
| pDONRLDIPF | 5’- GGGGACAAGTTTGTACAAAAAAGCAGGCTCTATGGCGCAAGATCACGACG -3’ |
| pDONRLDIPR | 5’- GGGGACCACTTTGTACAAGAAAGCTGGGTAGTTGGTTGATTCGATGTTTACC -3’ |
| pDONRDRP1AF | 5’- GGGGACAAGTTTGTACAAAAAAGCAGGCTGGATGGAAAATCTGATCTCTCTGG -3’ |
| pDONRDRP1AR | 5’- GGGGACCACTTTGTACAAGAAAGCTGGGTGCTTGGACCAAGCAACAGCATC -3’ |
